# Genetic drift can increase faster than abundance declines in harvested fish communities

**DOI:** 10.64898/2026.12.02.770809

**Authors:** Marine Beneat, Alaia Morell, Fabien Moullec, Nicolas Barrier, Yunne-Jai Shin, Bruno Ernande

**Author notes:** Corresponding author: Marine Beneat.

## Abstract

By increasing mortality, fishing truncates age and size-structure of exploited populations, affecting their dynamics and their genetics. Genetic drift has shown no uniform response to overfishing, but current expectations suggest that effective population size *N*_*e*_, which governs genetic drift, should decrease slower than census population size *N*_*T*_, increasing their ratio *N*_*e*_ /*N*_*T*_. We used a multispecies, age-structured community model including individual bioenergetics applied to the North Sea ecosystem, to test how this ratio responds to a gradient of fishing pressure across fifteen fish species with contrasting life histories. Census and effective population sizes declined or remained stable as fishing pressure increased, but species differed in the relative pace of these declines: *N*_*e*_/*N*_*T*_ increased in only six species, remained stable in six and decreased in three, for which effective size declined faster than census size. As generation length decreased in all species, the direction of these responses depended on adult lifespan in seven species and on the variance in lifetime reproductive success in eight others. This variance responded to fishing-induced changes in both survival and fecundity. Age truncation lowered it by removing old individuals, but it also raised it through a compensatory increase in reproductive disparity between ages, an effect that dominated where *N*_*e*_/*N*_*T*_ decreased; conversely, density-dependent fecundity plasticity generally lowered it. Genetic diversity can thus be lost faster than abundance in harvested populations, in which case the decline in abundance no longer provides an upper limit for that in effective size and abundance-based management underestimates genetic risk. Given the ongoing overexploitation of many marine fish stocks, this result raises concern for the long-term conservation and sustainable management of exploited populations, and calls for genetic indicators to be considered alongside abundance-based ones in fisheries management.

## Introduction

Exploitation is the primary driver of declines in marine fish populations worldwide (IPBES, 2019). Most industrial fisheries remove the largest individuals while leaving the remaining maturing individuals to reproduce and sustain population renewal. Such size-selective mortality truncates size and age structure, reducing longevity and altering reproductive success (Heino et al., 2015). These demographic changes matter particularly in marine fish, in which only a fraction of offspring survives to reproduce and fecundity, egg size and offspring quality increase with female body size. By selectively removing big old fat fecund female fish (BOFFFFs, Hixon et al., 2014), fishing shortens generation length, alters the variance in reproductive success among breeders and reduces the number of individuals reaching maturation age, three key demographic processes underlying the dynamics of genetic diversity across generations (Barnett et al., 2017).

Demography and population genetic diversity are intertwined because reproduction and survival determine genetic drift by defining which individuals contribute genetically to subsequent generations. In finite populations, allele frequencies fluctuate across generations because only a subset of individuals successfully reproduce. Such stochastic genetic drift progressively erodes genetic diversity and ultimately leads to the fixation or loss of alleles (Allendorf et al., 2024). As a result, genetic drift reduces the efficiency of selection in adaptive regions of the genome, increases the genetic load of deleterious recessive alleles and may ultimately compromise the adaptive potential of populations (Allendorf, 2017).

The intensity of genetic drift is inversely related to the effective population size (*N*_*e*_), defined as the size of an ideal Wright-Fisher population experiencing the same rate of genetic drift as the observed population (Wright, 1931). Natural fish populations depart from this idealised population through overlapping generations, fluctuating abundances and highly skewed reproductive success. *N*_*e*_ therefore quantifies how these demographic departures from the ideal population impact genetic drift and is defined as 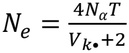. According to the Hill-Felsenstein framework for age-structured populations (Hill, 1972; Waples et al., 2011), *N*_*e*_ is expected to increase with population size (*N*_*α*_, here the number of adult recruits) and generation length (*T*) but decrease as the variance in lifetime reproductive success (*V*_*k*•_) increases. Longer generation times spread reproduction over more ages and reduce stochastic allele resampling, which generally increases *N*_*e*_. Conversely, when relatively few individuals produce a disproportionate fraction of the offspring surviving to reproduce, *V*_*k*•_ increases, reducing the number of individuals effectively transmitting genes to subsequent generations and thereby lowering *N*_*e*_.

Temporal changes in genetic diversity can be monitored using molecular markers that capture neutral and adaptive genome-wide genetic diversity. Notably, empirical studies have reported contrasting genetic responses to fishing. A meta-analysis by Pinsky and Palumbi (2014) found reduced microsatellite allelic diversity in overexploited marine fish populations, whereas other studies detected little or no temporal change despite substantial demographic declines, such as in North Sea Atlantic cod (Poulsen et al., 2006) or Bay of Biscay anchovy (Montes et al., 2016). Overall, although population size declines with fishing, genetic diversity erosion is not systematic.

These contrasting observations highlight that changes in census population size (*N*_*T*_) alone are insufficient to predict the genetic consequences of exploitation. Instead, these consequences depend on how fishing alters effective population size, as genetic drift is determined by the former rather than by *N*_*T*_. This distinction is particularly important because the ratio between effective and census population sizes (*N*_*e*_ /*N*_*T*_) is an essential indicator in conservation genetics, linking demographic changes to the rate of genetic drift (Palstra and Fraser, 2012). Monitoring *N*_*e*_/*N*_*T*_ trends flags genetic risk underestimated by standard abundance-based management. This ratio has recently gained attention in biodiversity conservation frameworks, including those of the IUCN and the Convention on Biological Diversity (CBD) (Waples, 2024). *N*_*e*_ /*N*_*T*_ is often extremely low in marine fish populations, particularly in species experiencing sweepstakes reproductive success, where high variance in reproductive success *V*_*k*•_ causes only a small fraction of individuals to contribute genetically to subsequent generations (Hedrick, 2005). Demographic theory predicts that *N*_*e*_/*N*_*T*_ may increase in response to exploitation despite population size reduction (Waples, 2024). By selectively removing older individuals, fishing shortens generation length but may also reduce lifetime *V*_*k*•_, thereby buffering declines in *N*_*e*_ relative to *N*_*T*_. This prediction was supported by a monospecific age-structured individual-based model (Kuparinen et al. 2016) parameterised for Atlantic cod, which showed that effective population size declined more slowly than census population size under exploitation, resulting in an increase in *N*_*e*_/*N*_*T*_. Declines in *N*_*T*_ could therefore be used as an upper limit for the expected reduction in *N*_*e*_ under exploitation. Some empirical findings also support this prediction, reporting either increasing (Cuveliers et al. 2011) or approximately constant *N*_*e*_/*N*_*T*_ (Hauser et al., 2002). However, we still know little about how *N*_*e*_ relates to *N*_*T*_: few empirical studies have measured both and their estimates are highly uncertain (Palstra and Fraser, 2012).

Demographic processes are emergent properties of ecological communities rather than intrinsic properties of isolated populations. Individual growth, maturation, reproduction and survival emerge from individuals’ bioenergetics, themselves determined by prey availability, competition and predation. The demographic determinants of the *N*_*e*_/*N*_*T*_, mainly generation length and the variance in lifetime reproductive success, therefore arise from the combined effects of ecological interactions and individual bioenergetics. Fishing may alter effective population size and *N*_*e*_/*N*_*T*_ through both direct mortality and indirect trophic and bioenergetic feedbacks that reshape life-history traits and demographic schedules. Eco-genetic models provide a framework for linking demographic, genetic and life-history processes (DeAngelis and Mooij, 2005; Lamarins et al., 2022). Such models predict that genetic drift increases under fishing pressure, whether estimated from simulated neutral genetic markers (Marty et al., 2015) or demographic methods (Kuparinen et al., 2016). Yet, existing models remain restricted to monospecific populations, where demographic rates are prescribed rather than emerging from ecological interactions and individual bioenergetics (McKenzie et al., 2024).

Here, we use the multispecies eco-genetic model OSMOSE (Morell et al., 2026, 2023) to explore the consequences of harvesting on the relationship between effective and census population sizes in exploited fish communities, using the North Sea as a case study, a well-documented trophic network with high functional diversity. OSMOSE is an individual-based spatially-explicit model that explicitly couples trophic interactions, individual bioenergetics and population dynamics. By simulating successive cohorts, OSMOSE provides the age-specific demographic rates needed to estimate effective population size using the method developed by Waples et al. (2011) for age-structured populations. This offers an integrated framework for investigating how harvesting influences effective and census population size in interacting fish communities. We ask whether, under increasing fishing pressure, fishing-induced declines in census population size translate into proportional declines in effective population size across fifteen harvested fish species and whether *N*_*e*_/*N*_*T*_ responds consistently across species. Three distinct patterns in the relationship between effective and census population sizes emerge, and we identify the demographic processes underlying these species-specific responses.

## Materials and methods

### 1. Modelling framework and study system

Our analyses used an existing configuration of the OSMOSE (Object-oriented Simulator of Marine Ecosystems) model applied to the Greater North Sea ecosystem with the bioenergetic module (Morell et al., 2026, 2023).

#### a. General description of OSMOSE

OSMOSE is an individual-based model (IBM) simulating ‘schools’; groups of biologically identical individuals (“super-individuals” in IBM terms), modelling movement, mortality, growth and reproduction of high trophic-level species. The emerging populations’ spatially explicit dynamics depend on the schools’ species, abundance, location, ontogenetic stage or age, and body size. School trophic interactions are based on opportunistic size-based predation of spatially co-occurring prey and predators, giving rise to density-dependent population dynamics (Shin and Cury, 2004, 2001).

The bioenergetic module of OSMOSE links prey ingestion, metabolism, growth and reproduction, thereby connecting individual energetic constraints to large-scale ecological dynamics and environmental conditions (fully described in Morell et al. (2023) and at https://github.com/osmose-model/osmose/wiki). A fraction of ingested prey is assimilated and assimilated energy is mobilised depending on temperature and oxygen availability. Mobilised energy first covers metabolic maintenance, which increases with temperature. Net energy remaining once temperature-dependent maintenance needs are supplied is distributed between growth and reproduction to account for physiological bioenergetic trade-offs (Quince et al., 2008). Reproduction begins after maturation, which occurs when the individual’s growth trajectory intersects with its deterministic maturation reaction (representing all possible combinations of age and size at maturation; Heino et al., 2002; Stearns et al., 1984; Stearns and Koella, 1986). Fecundity results from the accumulated gonad mass. Survival is also influenced by energy acquisition and allocation, as size-dependent predation and fishing mortality depend on the individual’s bioenergetically determined size, while starvation mortality occurs when available energy is insufficient to meet maintenance requirements. Therefore, emerging life-history traits (growth, maturation, reproduction, survival) explicitly represent phenotypic plasticity in response to variations in biotic (prey availability) and abiotic (temperature and oxygen) factors.

Total mortality combines natural mortality (i.e. cumulative predation, starvation and additional mortalities) and fishing mortality. Predation mortality results from opportunistic, size-based predation, which requires the spatial co-occurrence of predators and prey. Additional mortality includes larval, senescence (all individuals die at a species-specific terminal age, *ω*, reached by a negligible fraction of individuals, Table S2), disease, and non-explicitly modeled predators mortalities. Starvation mortality occurs when mobilized energy plus gonadal reserves cannot cover maintenance costs. Fishing mortality is the product of a species-specific maximum fishing mortality and a size-dependent selectivity curve, whose shape depends on the combination of fishing gears targeting the species (e.g. knife-edge or sigmoid for trawls, Gaussian for gillnets).

#### b. Application to the North Sea ecosystem

OSMOSE was configured to represent the North Sea-Eastern English Channel high trophic level (HTL) community over the 2010-2019 period, with a two-week (15-day) step (the complete parameterisation and calibration descriptions are available in (Morell et al., 2023). Of the 15 exploited fish species modelled (Table S1), five were small pelagic species, seven were demersal species and three were benthic flatfish, jointly accounting for ca. 90 % of the total fisheries landings in the area over 2010-2017 (ICES, areas 4abc and 7d).

The model grid (30 km × 30 km cells, excluding areas deeper than 200 m) and its forcings by the POLCOMS-ERSEM biogeochemical model (temperature, dissolved oxygen and low-trophic-level biomass; Butenschön et al., 2016) are described in Morell et al. (2023). Fishing selectivities were derived from stock assessments (ICES, 2016, 2018a, 2018b, 2018c, 2019a), with knife-edge selectivity as the default selectivity curve when fishing mortality rates per length class were not available (sprat, common dab, grey gurnard and hake) (Fig S1).

The model was parameterised and calibrated to reproduce a steady-state (climatological) representation of the ecosystem, based on fisheries landings (ICES database, ICES, 2019), biomass for assessed species, and length-at-age curves, all averaged over the period 2010-2019.

### 2. Fishing scenarios and simulation plan

The analysis focused on the 15 explicitly modelled fish species. Given the stochastic nature of OSMOSE, a single 80-year spin-up simulation was first performed to initialise the model. Its final state was then used as the common initial condition for five fishing scenarios, each simulated over 80 years to allow the ecosystem to reach an equilibrium state.

Fishing mortality rate at size *s* was defined as *F*(*s*) = *θ*_*F*_ *F*_*max*_ *q*(*s*), where *F*_*max*_ is the species-specific maximum fishing mortality rate, *q*(*s*) is the size-selective curve (Fig. S1) and *θ*_*F*_ is a scenario-specific multiplicative coefficient used to represent different fishing pressure levels. Five fishing scenarios were considered with *θ*_*F*_ *∈* {0.5; 0.75; 1; 1.25; 1.5}. *θ*_*F*_ = 1 corresponded to the baseline scenario, i.e., current fishing pressure, while *θ*_*F*_ = 0.5 or *θ*_*F*_ = 1.5 represented halved or increased by 50% fishing mortality rates relative to the baseline, respectively. For each target species, fishing pressure was modified independently by multiplying its maximum fishing mortality rate by *θ*_*F*_, while fishing mortality rates of the remaining species stayed unchanged (*θ*_*F*_=1). 20 replicates of the by-species five scenarios were simulated, resulting in a total of 1,500 simulations each lasting 200 years. Only outputs for the focal species over years 150–160 were retained.

### 3. Calculation of effective and census population size

For each focal species, fishing scenario, and replicate, calculations were conducted as follows. A cohort *y* was defined as the set of all schools of a given species born in the same year *y*. Cohort abundance, age-specific mortality and the number of eggs produced by mature individuals were extracted from the age at maturation α_*y*_ until the last individuals died at terminal age *ω*, and used to reconstruct cohort life tables; age-specific birth rate (*b*_*x,y*_, the mean number of newborns produced by an individual at age *x* in cohort *y*) and survival rate (*s*_*x,y*_, the probability of surviving from age *x* to *x* + 1 in cohort *y*) (Table 1).

**Table 1:**
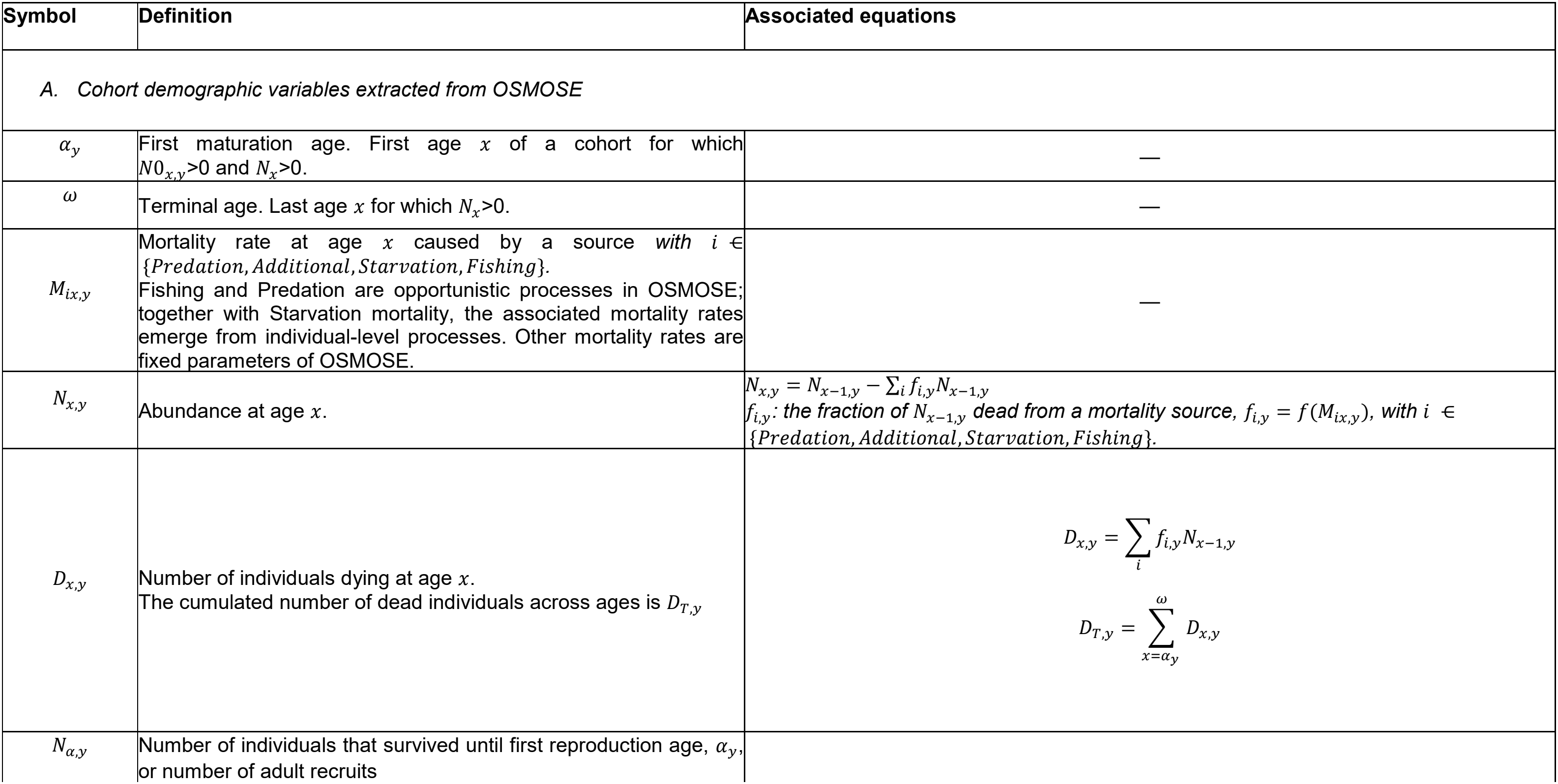
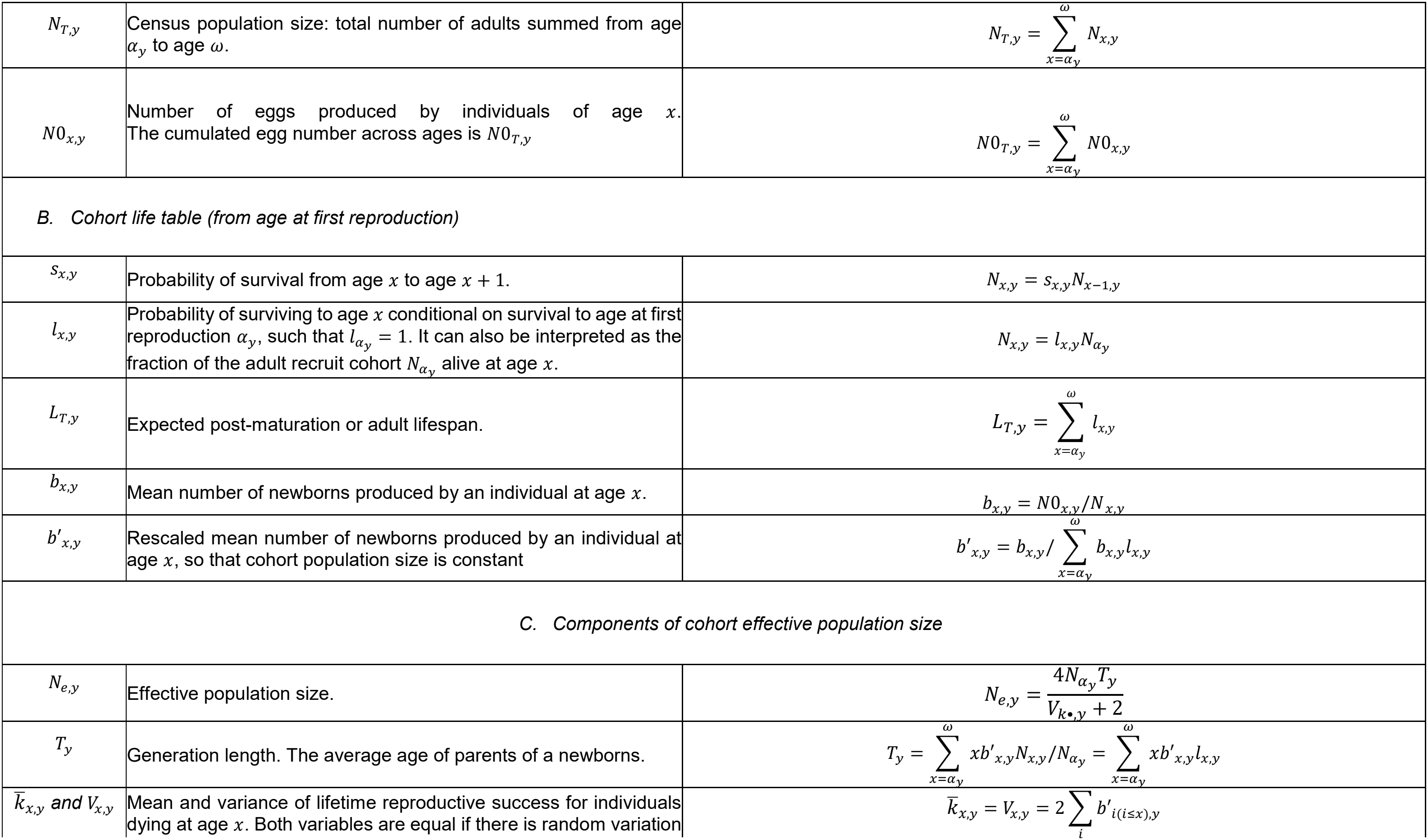
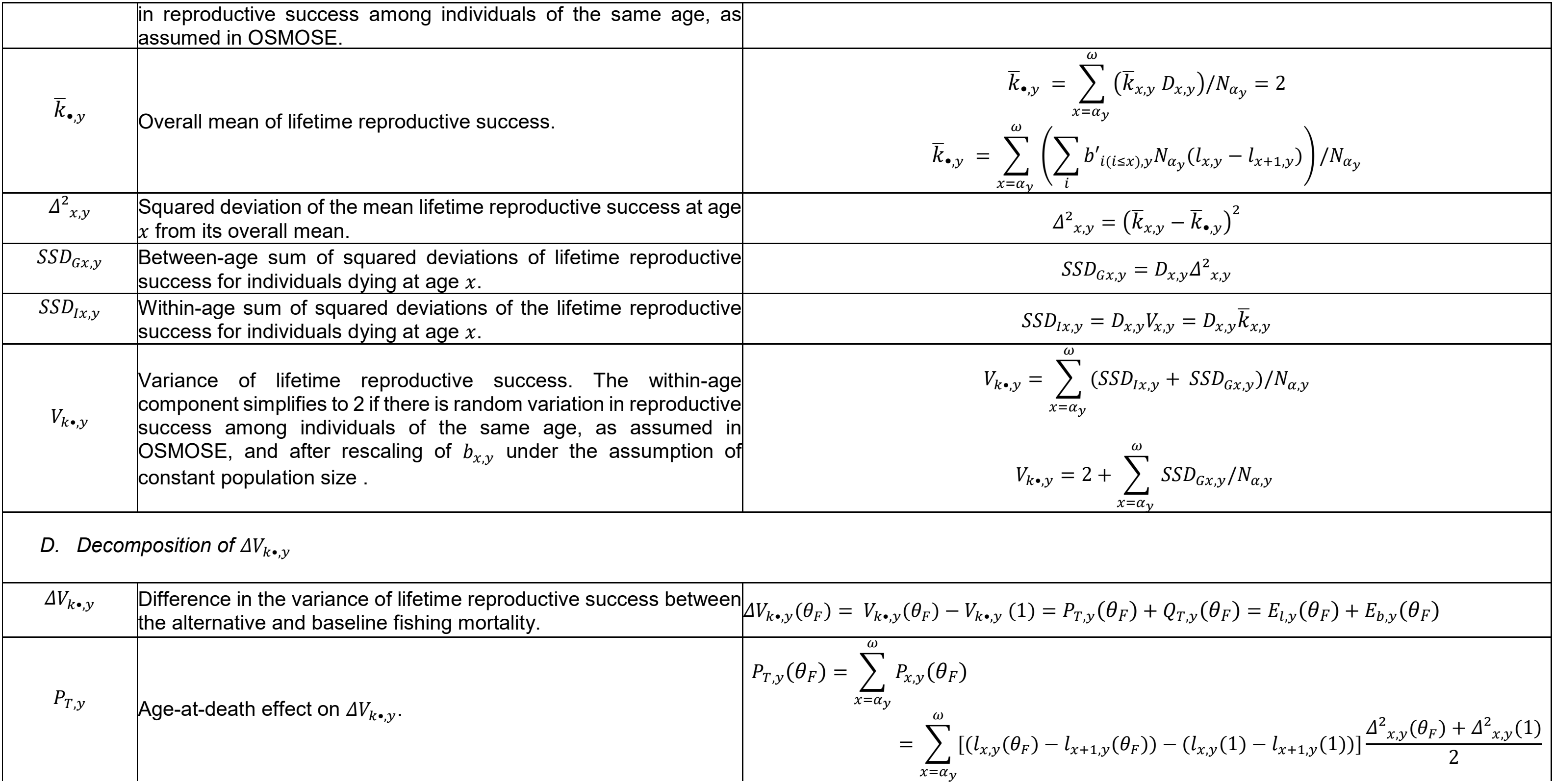
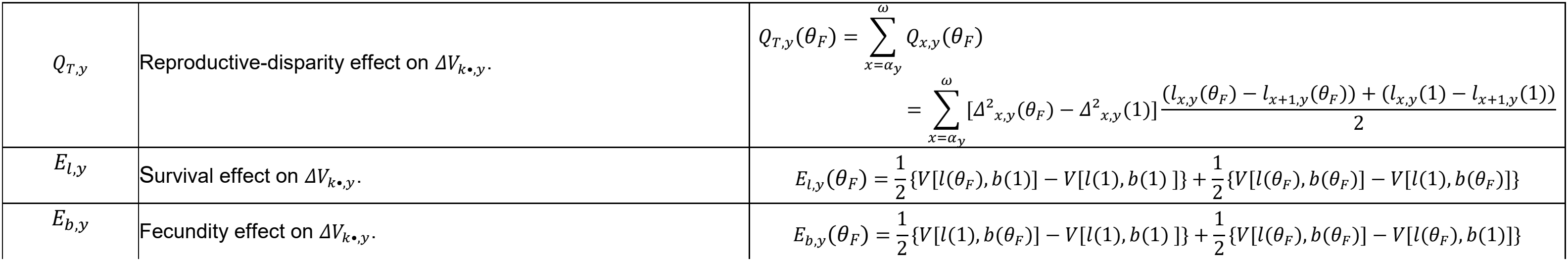
Notation and equations. All variables were calculated for each cohort *y*, species and replicate. Section A-C follow Waples et al. (2011); Section D decompose the change in *V*_*k*•_ relative to the baseline scenario *θ*_*F*_ = 1 (Materials and Methods, Section 4).

| **Symbol** | **Definition** | **Associated equations** |
|---|---|---|
| *A. Cohort demographic variables extracted from OSMOSE* |  |  |
| *α<sub>y</sub>* | First maturation age. First age *x* of a cohort for which *N*0<sub>*x,y*</sub>>0 and *N<sub>x</sub>*>0. | — |
| *ω* | Terminal age. Last age *x* for which *N<sub>x</sub>*>0. | — |
| *M<sub>ix,y</sub>* | Mortality rate at age *x* caused by a source *with i* ∈ {*Predation, Additional, Starvation, Fishing*}*.*<br>Fishing and Predation are opportunistic processes in OSMOSE; together with Starvation mortality, the associated mortality rates emerge from individual-level processes. Other mortality rates are fixed parameters of OSMOSE. | — |
| *N<sub>x,y</sub>* | Abundance at age *x*. | $N_{x,y} = N_{x-1,y} - \sum_i f_{i,y} N_{x-1,y}$<br>*f<sub>i,y</sub>: the fraction of N<sub>x−1,y</sub> dead from a mortality source, f<sub>i,y</sub> = f(M<sub>ix,y</sub>), with i* ∈ {*Predation, Additional, Starvation, Fishing*}*.* |
| *D<sub>x,y</sub>* | Number of individuals dying at age *x*.<br>The cumulated number of dead individuals across ages is *D<sub>T,y</sub>* | $D_{x,y} = \sum_i f_{i,y} N_{x-1,y}$<br>$D_{T,y} = \sum_{x=\alpha_y}^{\omega} D_{x,y}$ |
| *N<sub>α,y</sub>* | Number of individuals that survived until first reproduction age, *α<sub>y</sub>*, or number of adult recruits |  |
| *N<sub>T,y</sub>* | Census population size: total number of adults summed from age *α<sub>y</sub>* to age *ω*. | $N_{T,y} = \sum_{x=\alpha_y}^{\omega} N_{x,y}$ |
| *N*0<sub>*x,y*</sub> | Number of eggs produced by individuals of age *x*.<br>The cumulated egg number across ages is *N*0<sub>*T,y*</sub> | $N0_{T,y} = \sum_{x=\alpha_y}^{\omega} N0_{x,y}$ |
| *B. Cohort life table (from age at first reproduction)* |  |  |
| *s<sub>x,y</sub>* | Probability of survival from age *x* to age *x* + 1. | *N<sub>x,y</sub>* = *s<sub>x,y</sub>N<sub>x−1,y</sub>* |
| *l<sub>x,y</sub>* | Probability of surviving to age *x* conditional on survival to age at first reproduction *α<sub>y</sub>*, such that *l<sub>α<sub>y</sub></sub>* = 1. It can also be interpreted as the fraction of the adult recruit cohort *N<sub>α<sub>y</sub></sub>* alive at age *x*. | *N<sub>x,y</sub>* = *l<sub>x,y</sub>N<sub>α<sub>y</sub></sub>* |
| *L<sub>T,y</sub>* | Expected post-maturation or adult lifespan. | $L_{T,y} = \sum_{x=\alpha_y}^{\omega} l_{x,y}$ |
| *b<sub>x,y</sub>* | Mean number of newborns produced by an individual at age *x*. | *b<sub>x,y</sub>* = *N*0<sub>*x,y*</sub>/*N<sub>x,y</sub>* |
| *b′<sub>x,y</sub>* | Rescaled mean number of newborns produced by an individual at age *x*, so that cohort population size is constant | $b'_{x,y} = b_{x,y} / \sum_{x=\alpha_y}^{\omega} b_{x,y} l_{x,y}$ |
| *C. Components of cohort effective population size* |  |  |
| *N<sub>e,y</sub>* | Effective population size. | $N_{e,y} = \frac{4N_{\alpha_y} T_y}{V_{k\bullet,y} + 2}$ |
| *T<sub>y</sub>* | Generation length. The average age of parents of a newborns. | $T_y = \sum_{x=\alpha_y}^{\omega} xb'_{x,y} N_{x,y} / N_{\alpha_y} = \sum_{x=\alpha_y}^{\omega} xb'_{x,y} l_{x,y}$ |
| *k̄<sub>x,y</sub> and V<sub>x,y</sub>* | Mean and variance of lifetime reproductive success for individuals dying at age *x*. Both variables are equal if there is random variation in reproductive success among individuals of the same age, as assumed in OSMOSE. | $\overline{k}_{x,y} = V_{x,y} = 2 \sum_i b'_{i(i \leq x),y}$ |
| *k̄<sub>•,y</sub>* | Overall mean of lifetime reproductive success. | $\overline{k}_{\bullet,y} = \sum_{x=\alpha_y}^{\omega} (\overline{k}_{x,y} D_{x,y}) / N_{\alpha_y} = 2$<br>$\overline{k}_{\bullet,y} = \sum_{x=\alpha_y}^{\omega} \left( \sum_i b'_{i(i \leq x),y} N_{\alpha_y} (l_{x,y} - l_{x+1,y}) \right) / N_{\alpha_y}$ |
| *Δ<sup>2</sup><sub>x,y</sub>* | Squared deviation of the mean lifetime reproductive success at age *x* from its overall mean. | *Δ<sup>2</sup><sub>x,y</sub>* = (*k̄<sub>x,y</sub>* − *k̄<sub>•,y</sub>*)<sup>2</sup> |
| *SSD<sub>Gx,y</sub>* | Between-age sum of squared deviations of lifetime reproductive success for individuals dying at age *x*. | *SSD<sub>Gx,y</sub>* = *D<sub>x,y</sub>Δ<sup>2</sup><sub>x,y</sub>* |
| *SSD<sub>Ix,y</sub>* | Within-age sum of squared deviations of the lifetime reproductive success for individuals dying at age *x*. | *SSD<sub>Ix,y</sub>* = *D<sub>x,y</sub>V<sub>x,y</sub>* = *D<sub>x,y</sub>k̄<sub>x,y</sub>* |
| *V<sub>k•,y</sub>* | Variance of lifetime reproductive success. The within-age component simplifies to 2 if there is random variation in reproductive success among individuals of the same age, as assumed in OSMOSE, and after rescaling of *b<sub>x,y</sub>* under the assumption of constant population size . | $V_{k\bullet,y} = \sum_{x=\alpha_y}^{\omega} (SSD_{Ix,y} + SSD_{Gx,y}) / N_{\alpha,y}$<br>$V_{k\bullet,y} = 2 + \sum_{x=\alpha_y}^{\omega} SSD_{Gx,y} / N_{\alpha,y}$ |
| *D. Decomposition of ΔV<sub>k•,y</sub>* |  |  |
| *ΔV<sub>k•,y</sub>* | Difference in the variance of lifetime reproductive success between the alternative and baseline fishing mortality. | *ΔV<sub>k•,y</sub>*(*θ<sub>F</sub>*) = *V<sub>k•,y</sub>*(*θ<sub>F</sub>*) − *V<sub>k•,y</sub>* (1) = *P<sub>T,y</sub>*(*θ<sub>F</sub>*) + *Q<sub>T,y</sub>*(*θ<sub>F</sub>*) = *E<sub>l,y</sub>*(*θ<sub>F</sub>*) + *E<sub>b,y</sub>*(*θ<sub>F</sub>*) |
| *P<sub>T,y</sub>* | Age-at-death effect on *ΔV<sub>k•,y</sub>*. | $P_{T,y}(\theta_F) = \sum_{x=\alpha_y}^{\omega} P_{x,y}(\theta_F)$<br>$= \sum_{x=\alpha_y}^{\omega} [(l_{x,y}(\theta_F) - l_{x+1,y}(\theta_F)) - (l_{x,y}(1) - l_{x+1,y}(1))] \frac{\Delta^2{}_{x,y}(\theta_F) + \Delta^2{}_{x,y}(1)}{2}$ |
| *Q<sub>T,y</sub>* | Reproductive-disparity effect on *ΔV<sub>k•,y</sub>*. | $Q_{T,y}(\theta_F) = \sum_{x=\alpha_y}^{\omega} Q_{x,y}(\theta_F)$<br>$= \sum_{x=\alpha_y}^{\omega} [\Delta^2{}_{x,y}(\theta_F) - \Delta^2{}_{x,y}(1)] \frac{(l_{x,y}(\theta_F) - l_{x+1,y}(\theta_F)) + (l_{x,y}(1) - l_{x+1,y}(1))}{2}$ |
| *E<sub>l,y</sub>* | Survival effect on *ΔV<sub>k•,y</sub>*. | $E_{l,y}(\theta_F) = \frac{1}{2}\{V[l(\theta_F), b(1)] - V[l(1), b(1)]\} + \frac{1}{2}\{V[l(\theta_F), b(\theta_F)] - V[l(1), b(\theta_F)]\}$ |
| *E<sub>b,y</sub>* | Fecundity effect on *ΔV<sub>k•,y</sub>*. | $E_{b,y}(\theta_F) = \frac{1}{2}\{V[l(1), b(\theta_F)] - V[l(1), b(1)]\} + \frac{1}{2}\{V[l(\theta_F), b(\theta_F)] - V[l(\theta_F), b(1)]\}$ |

The effective population size *N*_*e,y*_ was estimated for each cohort *y* following the framework of Waples et al. (2011) (see Table 1 for variable definitions). Because OSMOSE represents species as diploid simultaneous hermaphrodites reproducing in pairs, each individual contributes to the next generation as both female and male. We therefore applied the effective population size estimator of Waples et al. (2011) for separate sexes with a 1:1 ratio of reproductive roles and identical age-specific rates, lifetime reproductive success being the sum of success in the two roles.

The Waples et al. (2011) framework estimates *N*_*e,y*_ under the assumption of constant population size and stable age structure. Because simulated populations can deviate from these assumptions (as do real populations), age-specific birth rates were rescaled to represent a population of constant size following Waples et al. (2011). For cohort *y*, the rescaled birth rate at each age *x* was calculated as 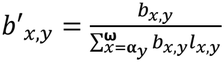, where 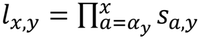 probability of surviving from the age at first reproduction *α*_*y*_ to age *x*, such that the rescaled population yields a constant number of recruits per cohort. Because egg production reflects the female reproductive role only, this rescaling ensures that each adult recruit produces on average one new adult recruit through its female role over its lifetime 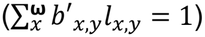, so that the cohort exactly replaces itself. The rescaled birth rates were used in all subsequent calculations.

Effective population size was calculated as:

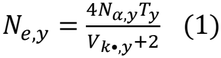

where N_α,y_ is the number of adult recruits, i.e. individuals from cohort y surviving to the age at first reproduction, T_y_ is the generation length and *V*_*k*•,*y*_ is the variance of lifetime reproductive success among individuals in the cohort. Following Waples et al. (2011), *V*_*k*•,*y*_ was calculated by partitioning it into between- and within-age components across ages at death. For individuals dying at age *x*, the mean lifetime reproductive success 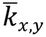 accounts for both reproductive roles: with identical age-specific rates for the two roles, 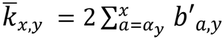 (i.e. two adults reproduced successfully twice to replace themselves both in the next generation). Its overall mean, 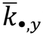 then equals 2, the value expected in a diploid population of constant size in which each newborn has exactly one female and one male parent (Waples et al., 2011). For individuals dying at age *x*, the between- and within-age sums of squared deviations of lifetime reproductive success were respectively calculated as *SSD*_*Gx,y*_ = *D*_*x,y*_*Δ*^2^_*x,y*_ and *SSD*_*Ix,y*_ = *D*_*x,y*_*V*_*x,y*_, where *D*_*x,y*_ is the number of individuals dying at age *x* in cohort *y*, 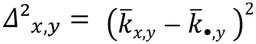 is the squared deviation between the age-specific mean lifetime reproductive success 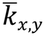 and its overall mean 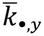 and *V*_*x,y*_ is the variance in lifetime reproductive success among individuals dying at age *x*. The total variance in lifetime reproductive success *V*_*k*•,*y*_ was then obtained by summing the between- and within-age components across ages and dividing by 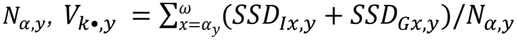. Under the assumption of random variation in reproductive success among individuals of the same age within each reproductive role, and in the absence of covariance between the female and male success of individuals of the same age, *V*_*x,y*_ can be approximated by the Poisson variance, such that 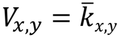 (Waples et al. 2011). The within-age component then simplifies to 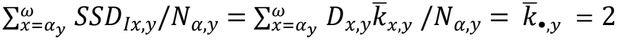 in rescaled populations of constant size. *V*_*k*•,*y*_ therefore simplified to

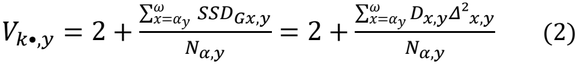

Census population size was calculated as:

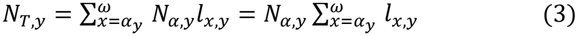

*N*_*T,y*_ therefore represents the total number of adults in the cohort from maturation age to terminal age.

Finally, given that *N*_*e*_ and *N*_*T*_ are both proportional to the number of adult recruits *N*_*α*_ (Eqs. 1 and 3), their ratio becomes:

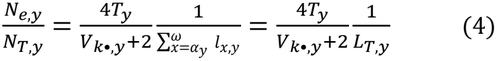

which does not scale with *N*_*α*_ (note however that *N*_*α*_ is involved in *V*_*k*•,*y*_ and *T*_*y*_ calculations) and depends primarily on generation length *T*_*y*_ and variance in lifetime reproductive success *V*_*k*•,*y*_, as well as on the sum of age-specific survivorships 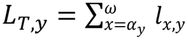, which represents the expected post-maturation or adult lifespan.

### 4. Decoupling the reproductive and survival drivers of variance in reproductive success

The change in *V*_*k*•,*y*_ with *θ*_*F*_ was decomposed in two complementary ways, by species, replicate and cohort. First, a Kitagawa decomposition (Kitagawa, 1955) separated the contribution of the distribution of ages at death (*D*_*x,y*_ /*N*_*α,y*_), and the age-specific squared deviation in lifetime reproductive success (*Δ*^2^_*x,y*_, Table 1). Second, a counterfactual decomposition (Machado and Mata, 2005), separated the contributions of fecundity and mortality on the change in *V*_*k*•_ with fishing.

Considering *ΔV*_*k*•,*y*_(*θ*_*F*_) = *V*_*k*•,*y*_ (*θ*_*F*_) − *V*_*k*•,*y*_ (1), where argument 1 denotes the baseline *θ*_*F*_ = 1, and Equation 2, *ΔV*_*k*•,*y*_ was expressed as a function of *Δ*^2^_*x,y*_ and *D*_*x,y*_ /*N*_*α,y*_ as (Kitagawa, 1955):

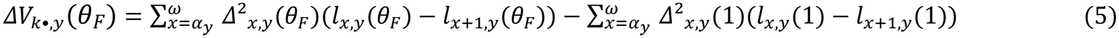

where *D*_*x,y*_/*N*_*α,y*_ was simplified into *l*_*x,y*_ − *l*_*x*+1,*y*_ as *D*_*x,y*_ = *N*_*α,y*_(*l*_*x,y*_ − *l*_*x*+1,*y*_) allowed to cancel out *N*_*α,y*_. Therefore, the change in *V*_*k*•,*y*_ could be partitioned between the change in distribution of ages at death *l*_*x,y*_ − *l*_*x*+1,*y*_ (age-at-death effect, *P*_*x,y*_), and the change in *Δ*^2^_*x,y*_, the lifetime reproductive success between individuals dying at different ages (reproductive-disparity effect, *Q*_*x,y*_). For each replicate and fishing coefficient *θ*_*F*_, the mean effect of each portion of *ΔV*_*k*•,*y*_ was estimated as the weighted mean deviation from the baseline, such as:

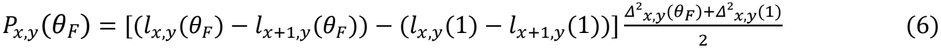

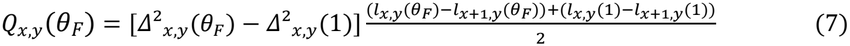

The change in *V*_*k*•,*y*_ was then the sum of both effects:

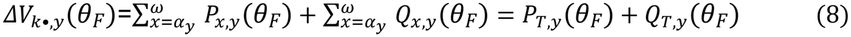

The counterfactual decomposition (Machado and Mata, 2005) explained fisheries-driven changes in *V*_*k*•_ from changes in birth rate (*b*_*x,y*_) and survivorship (*l*_*x,y*_). By construction, survivorship affects both components of *V*_*k*•,*y*_, directly through the distribution of ages at death *D*_*x,y*_/*N*_*α,y*_ = *l*_*x,y*_ − *l*_*x*+1,*y*_ and indirectly through the rescaling of birth rates, which modifies *Δ*^2^_*x,y*_; birth rate affects *Δ*^2^_*x,y*_ only, and only through the shape of its age profile, since rescaling cancels proportional changes at all ages (Table 1).

To disentangle the two effects, four instances of the variance in reproductive success *V*[*l*(*θ*_*Fl*_), *b*(*θ*_*Fb*_)] were calculated, by associating age-specific survivorship *l*(*θ*_*Fl*_) and birth rate *b*(*θ*_*Fb*_) resulting from simulations with distinct fishing coefficients, (*θ*_*Fl*_, *θ*_*Fb*_) *∈* (*θ*_*F*_ = 1, *θ*_*F*_), where *θ*_*F*_ = 1 corresponds to the baseline scenario. The survival (*E*_*l,y*_) and fecundity (*E*_*b,y*_) effects on *ΔV*_*k*•,*y*_ were then given as:

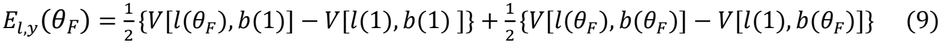

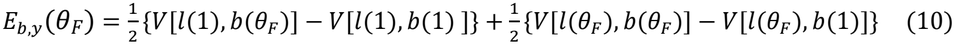

where *E*_*l,y*_ captures all mortality sources (fishing, predation, starvation and the associated additional mortality) and *E*_*b,y*_ the bioenergetic determinants of fecundity, so that:

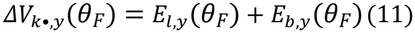

### 5. Summary statistics and analyses of the census and effective population size responses

For each focal species, within each replicate, effective population size *N*_*e,y*_ was averaged over cohorts born in years 150 to 160 (i.e. *y* = 150, …,160) using the harmonic mean, yielding *N*_*e*_, because drift accumulates multiplicatively across generations, so that long-term effective size is the harmonic mean of its successive values. Census size *N*_*T,y*_ was averaged in the same way, yielding *N*_*T*_, so that their ratio *N*_*e*_ /*N*_*T*_ compared consistent quantities (Waples, 2024). In contrast, the components of *N*_*e,y*_ (e.g. *T*_*y*_, *V*_*k*•,*y*_, *P*_*x,y*_, *E*_*b,y*_), which describe the demographic schedule of each cohort and do not accumulate across cohorts, were averaged arithmetically across the same cohorts. For variables with an age dimension, cumulative values across ages were calculated for each replicate (e.g.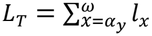) after averaging across cohorts, and are always denoted with a subscript *T* (not to be confused with generation length *T*), e.g. *L*_*T*_. All quantities were then averaged arithmetically across replicates and the standard deviation among replicates was used to represent the between-replicate variability.

Responses to fishing were expressed relative to the baseline fishing mortality *θ*_*F*_ = 1 in two ways. For of *N*_*e*_/*N*_*T*_, *N*_*e*_, *N*_*T*_, *T, V*_*k*•_ and *L*_*T*_, the relative response was computed as 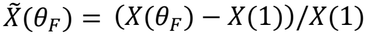, where *X*(1) and *X*(*θ*_*F*_) are the variable means across replicates under baseline *θ*_*F*_ = 1 and alternative *θ*_*F*_ ≠ 1 fishing mortality, respectively. Because 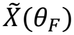 is a non-linear function of two random variables (*X*(1) and *X*(*θ*_*F*_)), replicates being independent between scenarios, its expected value and variance across replicates were approximated using the delta method (Oehlert, 1992).

In contrast *P*_*T*_, *Q*_*T*_, *E*_*l*_ and *E*_*b*_ are already differences from the baseline scenario (Eqs. 6-10) and were therefore scaled by the baseline variance for each fishing coefficient 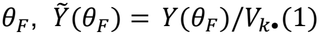, where *Y*(*θ*_*F*_) is the variable mean across replicates under alternative fishing mortality and *V*_*k*•_(1) the variance in reproductive success under baseline fishing mortality, so that they sum to the relative response of 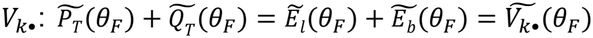. Because each decomposition combines a replicate under *θ*_*F*_ with a replicate under the baseline, the expected value and variance of 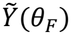 were approximated using random pairing of replicates.

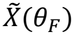 *and* 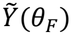 approximations were used to compute the mean relative response and its 95% confidence interval, with 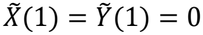 by definition. The response of each variable 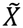 was characterized by its slope against *θ*_*F*_, estimated by a regression weighted by the inverse of the confidence interval width. It was considered constant (i.e., non responsive to fishing) when the absolute slope was below 0.1, i.e. a change of less than 10% over the range of fishing coefficients explored (*θ*_*F*_ from 0.5 to 1.5), and otherwise an increase or a decrease according to its sign. We used this threshold of biological relevance rather than significance tests, whose outcome in simulation studies mainly reflects the arbitrary number of replicates (White et al., 2014). Because 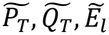 and 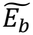 partition the response of 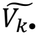, whose trend was characterized by its slope, they were used to identify which effect drove this response, from their sign and dominance under low (*θ*_*F*_ = 0.5) and high (*θ*_*F*_ = 1.5 or 1.25 when populations nearly collapsed at 1.5) fishing pressure.

We analysed the relative responses of *N*_*T*_, *N*_*e*_ and *N*_*e*_ /*N*_*T*_ to fishing pressure *θ*_*F*_, then of the components of *N*_*e*_/*N*_*T*_ (*N*_*α*_, *T, V*_*k*•_, *T*/*V*_*k*•_ and *L*_*T*_) and of the components contributing to *V*_*k*•_ itself (*P*_*T*_, *Q*_*T*_, *E*_*l*_, *E*_*b*_).

## Results

### 1. As effective and census population sizes decline with fishing in most species, the response of their ratio varies among species

Census (*N*_*T*_) and effective population sizes (*N*_*e*_) declined with increasing *θ*_*F*_ in all species except haddock, in which both were insensitive (Tables 2 and S3, Fig. S2). Increasing *θ*_*F*_ led to the collapse (90 to 100 % decline in *N*_*T*_ and *N*_*e*_) of Atlantic cod, grey gurnard and hake from *θ*_*F*_ = 1.25, and of Norway pout, sandeel and whiting at *θ*_*F*_ = 1.5.

**Table 2:** Slopes of the relative response of *N*_*e*_/*N*_*T*_ and its components to the fishing coefficient *θ*_*F*_, relative to *θ*_*F*_ = 1, per species, estimated by regression weighted by the inverse of the confidence interval width. Blue indicates negative slopes and red positive ones. Colour intensity increases with slope magnitude and scale is truncated at −1 and +1, so that values beyond this range are shown at extreme intensity to improve contrast. Values in parentheses are responses that were considered constant, i.e. with absolute slope below 0.1. For species near collapse, slopes were computed over non-collapsed scenarios only (Table S3). Species are ordered by the slope of *N*_*e*_/*N*_*T*_.

|  | N<sub>e</sub>/NT | N<sub>e</sub> | NT | T | Vk. | T/Vk. | L<sub>T</sub> |
|---|---|---|---|---|---|---|---|
| Grey gurnard | **-0.56** | **-22** | **-17** | **-1** | **0.56** | **-2.1** | **-1.2** |
| European plaice | **-0.32** | **-0.57** | **-0.3** | **-0.18** | **0.55** | **-0.63** | **-0.37** |
| Common dab | **-0.16** | **-0.38** | **-0.23** | **-0.11** | **0.22** | **-0.32** | **-0.17** |
| Horse mackerel | **(-0.03)** | **-0.41** | **-0.38** | **-0.11** | **(-0.01)** | **-0.11** | **(-0.08)** |
| Atlantic mackerel | **(0.01)** | **-1.5** | **-1.5** | **-0.27** | **(0.09)** | **-0.36** | **-0.35** |
| Haddock | **(0.01)** | **(-0.03)** | **(-0.04)** | **(-0.04)** | **(-0.02)** | **(-0.02)** | **(-0.03)** |
| Norway pout | **(0.03)** | **-2.1** | **-2.2** | **-0.36** | **-0.21** | **-0.13** | **-0.17** |
| European sprat | **(0.04)** | **-1.1** | **-1.1** | **-0.2** | **-0.19** | **(-0.04)** | **(-0.02)** |
| Atlantic cod | **(0.06)** | **-34** | **-35** | **-0.15** | **(-0.01)** | **-0.14** | **-0.21** |
| Common sole | **0.13** | **-1.4** | **-1.4** | **-0.28** | **-0.21** | **(-0.06)** | **-0.2** |
| Atlantic herring | **0.19** | **-0.34** | **-0.53** | **-0.28** | **-0.33** | **(0.05)** | **-0.15** |
| Sandeel | **0.31** | **-2.8** | **-2.9** | **-0.76** | **-0.62** | **-0.12** | **-0.47** |
| Whiting | **0.34** | **-3.4** | **-3.5** | **-0.31** | **-0.69** | **0.45** | **0.12** |
| Saithe | **0.38** | **-1.6** | **-1.7** | **-0.13** | **-0.29** | **0.13** | **-0.23** |
| Hake | **0.45** | **-68** | **-84** | **-0.37** | **-0.91** | **0.39** | **(-0.07)** |

*N*_*e*_/*N*_*T*_ increased with increasing *θ*_*F*_ in six species (Atlantic herring, common sole, hake, saithe, sandeel and whiting), in which *N*_*T*_ declined faster than *N*_*e*_ (Table 2, Figs. 1 and S2). In contrast, it decreased in three species (common dab, European plaice and grey gurnard), because *N*_*e*_ decreased faster than *N*_*T*_. Finally, it remained constant in the six other species, either because *N*_*T*_ and *N*_*e*_ declined at similar rates (Atlantic cod, Atlantic mackerel, European sprat, horse mackerel and Norway pout), or because both were insensitive to *θ*_*F*_ (haddock).

**Figure 1:**
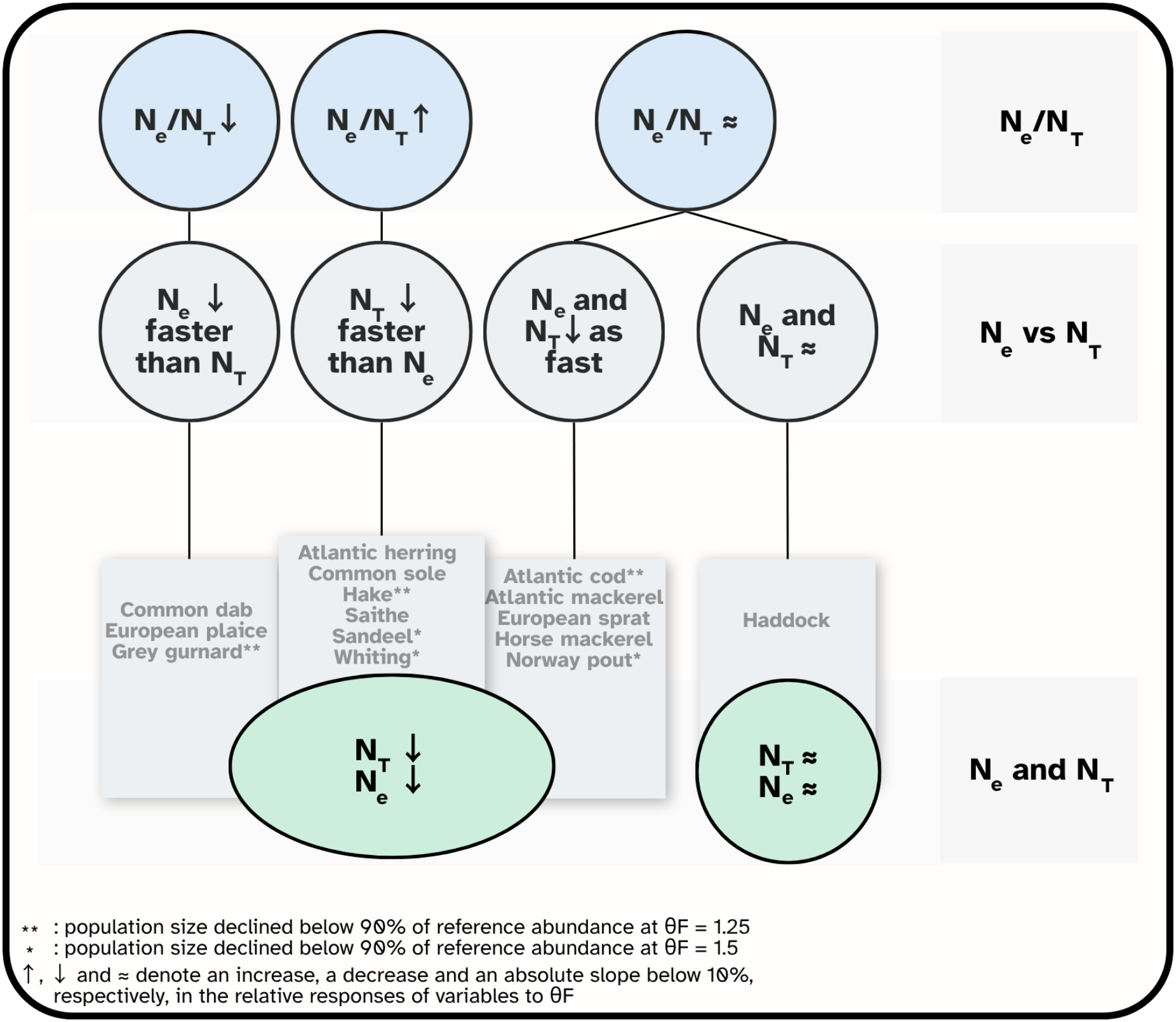
Species-specific responses of *N*_*e*_, *N*_*T*_ and their ratio to increasing fishing coefficient *θ*_*F*_. Each branch starts from the response of the ratio *N*_*e*_/*N*_*T*_ which is then decomposed into *N*_*e*_ and *N*_*T*_ responses to increasing exploitation.

### 2. Generation length, variance in lifetime reproductive success and expected adult lifespan have species-specific roles in the effective-to-census population size ratio response to fishing pressure

As expected, generation length *T* declined for all species with increasing fishing pressure *θ*_*F*_, except haddock (Table 2, Figs. 2 and S3), as increasing fishing mortality reduces survival to older ages and thereby shifts reproductive success towards younger ages. This effect is expected to be stronger for species for which fishing mortality increases with body size, and hence age, as is the case for most species in our model (Fig. S1). *T* reflects the mean age at reproduction weighted by age-specific newborn production *b*_*x,y*_, i.e., the mean age at which parental genes are passed on to the next cohort. A decline in generation length is therefore a sign of a redistribution of reproductive success towards younger ages.

**Figure 2:**
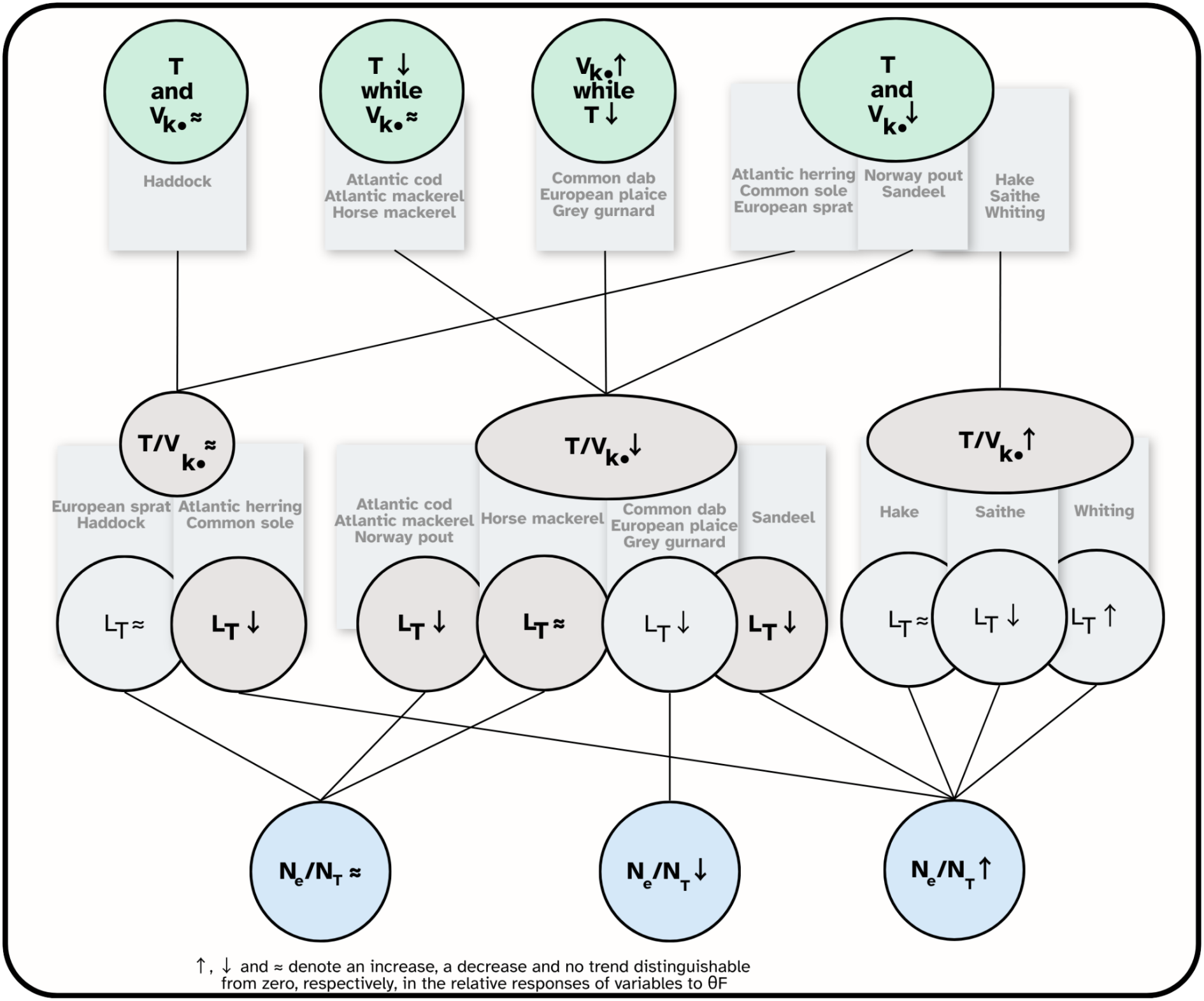
Species-specific responses of *T, V*_*k*•_ and *L*_*T*_ to increasing fishing coefficient *θ*_*F*_ leading to those of *N*_*e*_/*N*_*T*_. Each branch starts from the responses of *T* and *V*_*k*•_, which are then combined into that of their ratio (*T*/*V*_*k*•_), and then further combined with that of *L*_*T*_. Species with similar trends in *T* and *V*_*k*•_ can have different responses of *T*/*V*_*k*•_. Depending on the species, the response of *N*_*e*_/*N*_*T*_ is explained by *T*/*V*_*k*•_ (grey circles), or by *L*_*T*_ (brown circles and bold text).

Contrary to expectations, variance in lifetime reproductive success (*V*_*k*•_) showed contrasting responses to *θ*_*F*_ among species (Table 2, Figs. 2 and S3). It remained constant in four (Atlantic cod, Atlantic mackerel, haddock and horse mackerel) and increased in the three species with a decreasing *N*_*e*_/*N*_*T*_ (common dab, European plaice, and grey gurnard). A decrease in *V*_*k*•_ was expected, and observed in the remaining eight species, as increased fishing mortality reduces survival to older ages, which was thought to both shift reproductive success towards younger ages and reduce its variation across ages. However, a shift towards younger ages does not necessarily imply a reduction in variance, as changes in age-specific survival and fecundity can alter the distribution of reproductive success in different ways.

As a result, the ratio *T*/*V*_*k*•_ increased when *V*_*k*•_ declined faster than *T* with *θ*_*F*_ (hake, saithe and whiting) (Table 2, Figs. 2 and S3). It decreased when *V*_*k*•_ increased (common dab, European plaice and grey gurnard), when *V*_*k*•_ remained constant and *T* declined (Atlantic cod, Atlantic mackerel and horse mackerel) and when *T* declined faster than *V*_*k*•_ (Norway pout and sandeel). It remained constant either when *T* and *V*_*k*•_ declined at similar rates (Atlantic herring, common sole and European sprat) or when both *T* and *V*_*k*•_ remained constant (haddock).

The trend of *T*/*V*_*k*•_ matched that of *N*_*e*_/*N*_*T*_ in eight species: both decreased in common dab, European plaice and grey gurnard, driven by the increase in *V*_*k*•_, both increased in hake, saithe and whiting and both remained constant in European sprat and haddock (Table 2, Figs. 2, S2 and S3). In the remaining seven species *N*_*e*_/*N*_*T*_ remained constant while *T*/*V*_*k*•_ decreased (Atlantic cod, Atlantic mackerel, horse mackerel and Norway pout) or *N*_*e*_ /*N*_*T*_ increased while *T*/*V*_*k*•_ remained constant (Atlantic herring and common sole) and *T*/*V*_*k*•_ declined (sandeel).

These differences in trends between *T*/*V*_*k*•_ and *N*_*e*_/*N*_*T*_ were explained by the expected adult lifespan *L*_*T*_ (Figs. 2 and S4). Because *N*_*e*_/*N*_*T*_ is proportional to the ratio of (*T*/*V*_*k*•_)/*L*_*T*_ (Eq. 4), a decrease in *L*_*T*_ increases *N*_*e*_/*N*_*T*_, so that divergences in the direction or amplitude of the responses of *T*/*V*_*k*•_ and *L*_*T*_ can change the response of *N*_*e*_/*N*_*T*_ expected from *T*/*V*_*k*•_ alone. As expected, *L*_*T*_ decreased with increasing fishing pressure *θ*_*F*_ in most species, but was insensitive in European sprat, haddock, hake, and horse mackerel and increased in whiting (for which *T*/*V*_*k*•_ increased faster, so that *N*_*e*_ /*N*_*T*_ still increased). In Atlantic herring, common sole and sandeel it decreased while *T*/*V*_*k*•_ remained constant or declined, which explained the increase in *N*_*e*_/*N*_*T*_. In Atlantic cod, Atlantic mackerel, horse mackerel and Norway pout, *L*_*T*_ (though with an absolute slope below 0.1 for horse mackerel) and *T*/*V*_*k*•_ decreased at the same rate, so that *N*_*e*_/*N*_*T*_ was stable.

The direction of the *N*_*e*_ /*N*_*T*_ response thus depended primarily on *V*_*k*•_ in eight species and on *L*_*T*_ in the seven others (Figs. 2 and S4).

### 3. The response of variance in lifetime reproductive success to fishing pressure depends on two opposing effects: the distribution of ages at death and age-specific deviations in reproductive success

The age-at-death (*P*_*T*_) and reproductive-disparity (*Q*_*T*_) effects acted in opposite directions in all species except whiting, in which the reproductive-disparity effect was negligible (Figs. 3 and S5). Under low fishing (*θ*_*F*_ = 0.5), the age-at-death effect was positive and the reproductive-disparity effect negative in all fifteen species: as more adult recruits survived to old ages, deaths shifted towards ages with larger squared deviations in lifetime reproductive success (*P*_*T*_ > 0, i.e. an increase in *V*_*k*•_). At the same time, the age-specific squared deviations themselves decreased (relative *Q*_*T*_ < 0, i.e. a decrease in *V*_*k*•_). Under high fishing (*θ*_*F*_ = 1.5 or *θ*_*F*_ = 1.25 depending on species), the signs were reversed in all species for which a high fishing scenario was available. Deaths shifted towards ages with smaller squared deviations (relative *P*_*T*_ < 0), while the age-specific squared deviations increased (relative *Q*_*T*_ > 0).

**Figure 3:**
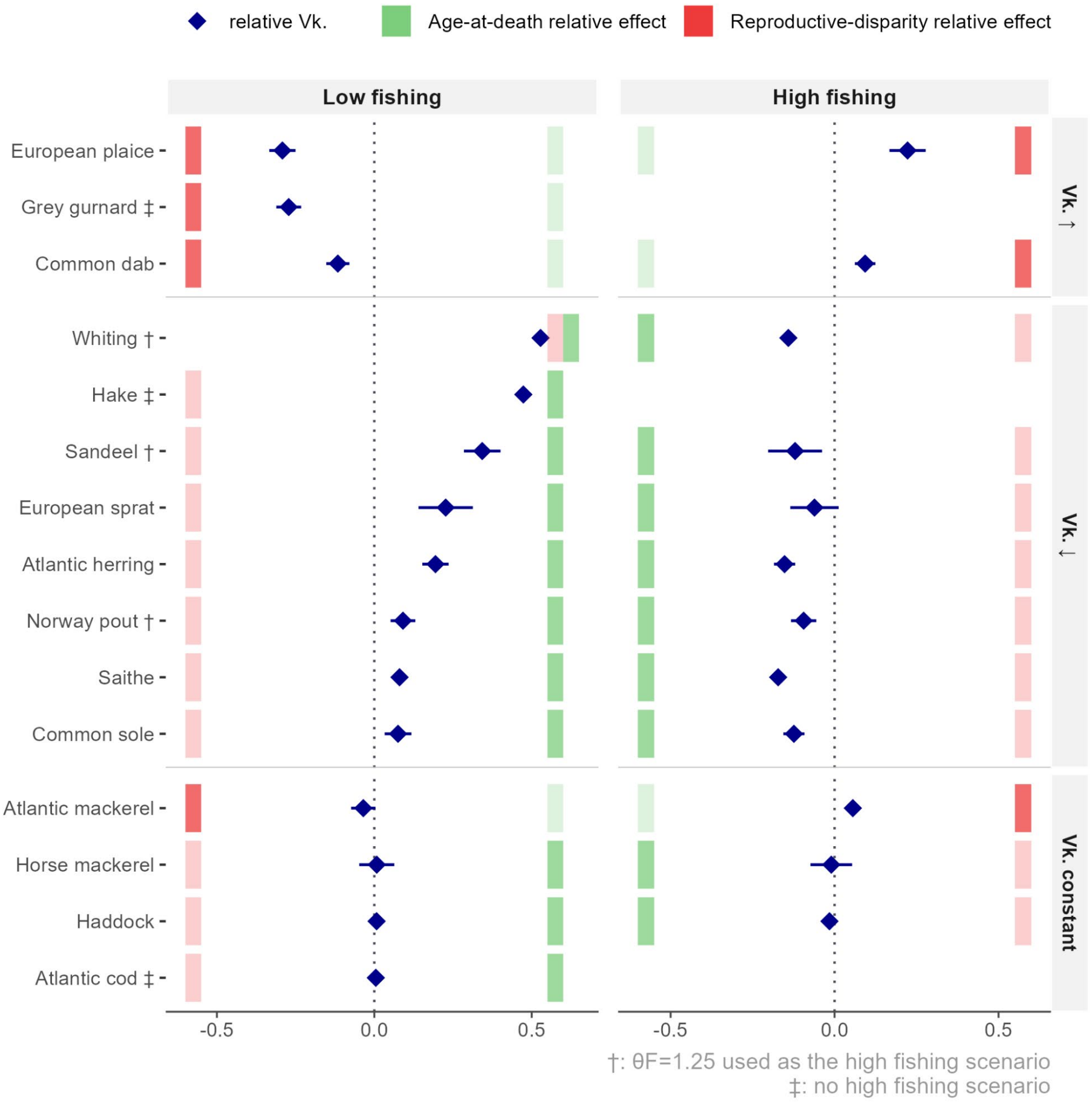
Species-specific signs of the relative age-at-death (*P*_*T*_) and reproductive-disparity (*Q*_*T*_) effects underlying the relative response of the variance in lifetime reproductive success (*V*_*k*•_) to low (*θ*_*F*_ = 0.5) and high (*θ*_*F*_ = 1.5) fishing pressure. *P*_*T*_ and *Q*_*T*_ result from a Kitagawa decomposition of the change in *V*_*k*•_, relative to the baseline scenario *θ*_*F*_ = 1, so that *V*_*k*•_ = *P*_*T*_ + *Q*_*T*_. For each species, *P*_*T*_ (green) and *Q*_*T*_ (red) are placed on the side of the vertical line *V*_*k*•_ = 0 that corresponds to their sign; saturated colours indicate the dominant effect and pale colours the other one. Diamonds show relative *V*_*k*•_ and bars its 95% confidence interval across replicates. Species are grouped according to the response of *V*_*k*•_ to increasing *θ*_*F*_ (↑, ↓ and “constant” denote an increase, a decrease and an absolute slope below 0.1, respectively; Fig. S3). †: *θ*_*F*_ = 1.25 used as the high fishing scenario because of near-collapse at *θ*_*F*_ = 1.5; ‡: no high fishing scenario because of near-collapse from *θ*_*F*_ = 1.25 onwards (see Table S3). Values of *P*_*T*_ and *Q*_*T*_ are given in Fig. S5.

Which of the two effects dominated matched the three patterns of response of *V*_*k*•_ to fishing pressure *θ*_*F*_ (Figs. 3 and S3). In the three species for which *V*_*k*•_ increased with *θ*_*F*_ (common dab, European plaice and grey gurnard), the reproductive-disparity effect prevailed under low fishing and, where available, high fishing, so that *V*_*k*•_ increased with *θ*_*F*_. Conversely, in the eight species in which *V*_*k*•_ decreased, the age-at-death effect dominated under both fishing pressures. In the four species in which *V*_*k*•_ remained stable (Atlantic cod, Atlantic mackerel, haddock, horse mackerel), the two effects nearly balanced each other (e.g., haddock: *P*_*T*_ = 0.13 and *Q*_*T*_ = −0.12 under low fishing, *P*_*T*_ = −0.12 and *Q*_*T*_ = 0.10 under high fishing; Fig. S5). Both effects were often large compared to the resulting relative change in lifetime reproductive success *ΔV*_*k*•_, so that the response of *V*_*k*•_ resulted from a partial compensation between them (e.g., under high fishing, *P*_*T*_ = −0.65 and *Q*_*T*_ = 0.87 in European plaice, for *ΔV*_*k*•_ = 0.22; Fig. S5). Small differences in the balance between the two opposing effects were thus sufficient to change the direction of the response of *V*_*k*•_ among species.

### 4. Depending on the species, the response of variance in lifetime reproductive success is driven by changes in survival or in fecundity

In the three species for which *V*_*k*•_ increased with *θ*_*F*_, the survival effect *E*_*l*_ dominated and was negative under low fishing and positive under high fishing where available, thus determining the direction of *V*_*k*•_ (Figs. 4 and S6). The fecundity effect *E*_*b*_ was either negligible (common dab) or of the same sign (European plaice) or of opposite sign (grey gurnard) but much smaller in absolute value than the survival effect *E*_*l*_. Since the age-at-death effect *P*_*T*_, which depends on survival only, opposed the increase in *V*_*k*•_ in these species (previous Section), the reproductive-disparity effect *Q*_*T*_ that dominated *V*_*k*•_ arose mainly from the rescaling of birth rates following changes in survival, rather than from changes in the age profile of fecundity. The eight species for which *V*_*k*•_ decreased with *θ*_*F*_ were distributed into four groups (Figs. 4 and S6). In hake and whiting, *E*_*l*_ also dominated, being positive under low fishing and negative under high fishing, while *E*_*b*_ was of the same sign and small. In common sole, Norway pout, saithe and sandeel, *E*_*b*_ prevailed instead, being positive under low fishing and negative under high fishing. *E*_*l*_ was of opposite sign and weaker, so that changes in survival alone would have pushed *V*_*k*•_ in the opposite direction in these four species. Finally, Atlantic herring and European sprat represented two intermediate cases. In Atlantic herring both effects had the same sign under each fishing pressure, positive under low fishing and negative under high fishing, and *E*_*b*_ effect was slightly stronger than *E*_*l*_. In European sprat, *E*_*l*_ was always positive and dominated at low fishing, while *E*_*b*_ effect went from positive to negative and dominated at high fishing pressure.

**Figure 4:**
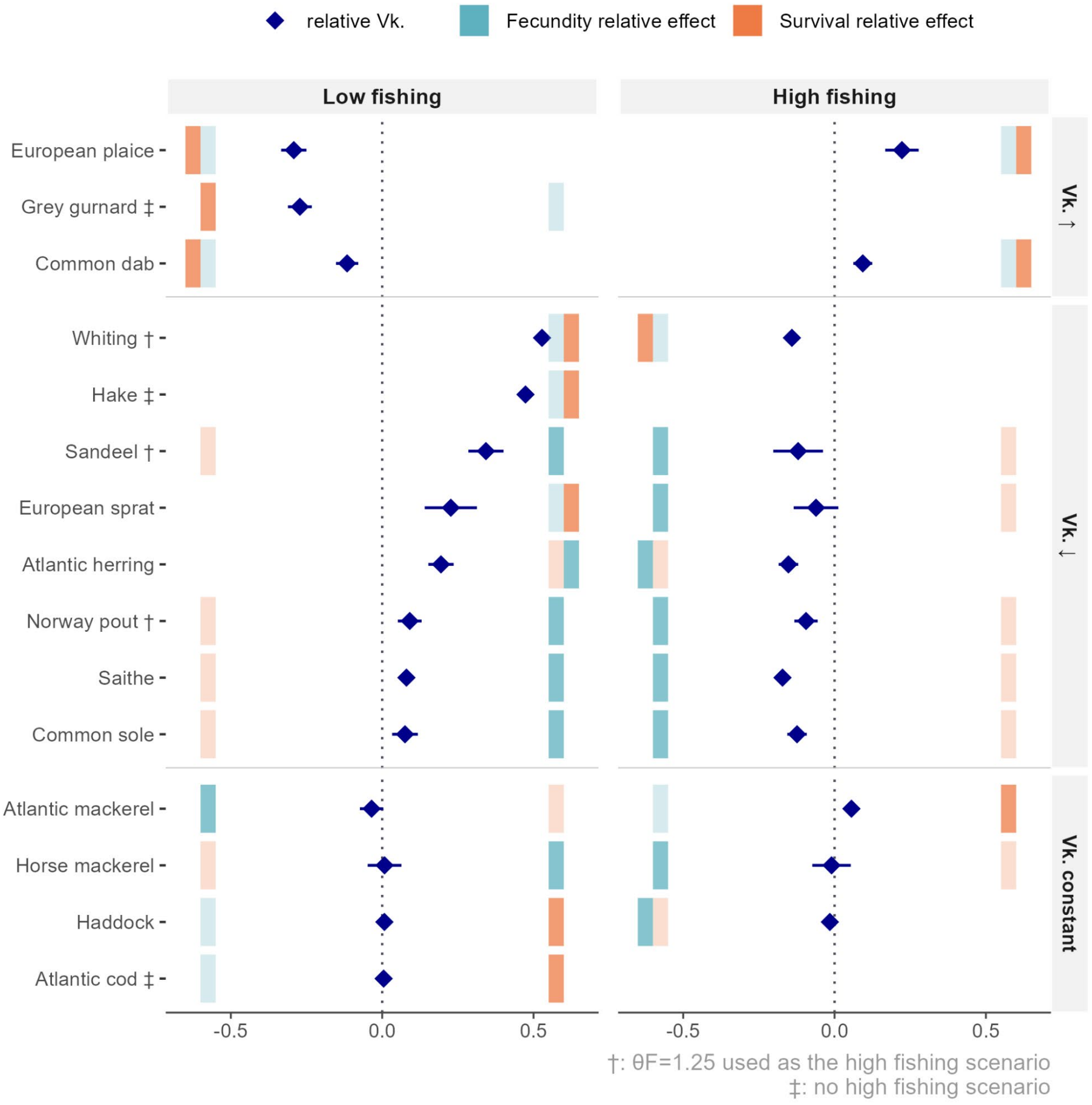
Species-specific signs of the survival (*E*_*l*_) and fecundity (*E*_*b*_) effects underlying the relative response of the variance in lifetime reproductive success (*V*_*k*•_) to low (*θ*_*F*_ = 0.5) and high (*θ*_*F*_ = 1.5) fishing pressure. *E*_*l*_ and *E*_*b*_ result from a counterfactual decomposition in which survival (*l*_*x*_) and fecundity (*b*_*x*_) schedules were exchanged between each fishing scenario and the baseline scenario *θ*_*F*_ = 1. For each species, *E*_*l*_ (orange) and *E*_*b*_ (blue) are placed on the side of the vertical line *V*_*k*•_ = 0 that corresponds to their sign; saturated colours indicate the dominant effect and pale colours the other one. Diamonds show relative *V*_*k*•_ and bars its 95% confidence interval across replicates. Species are grouped according to the response of *V*_*k*•_ to increasing *θ*_*F*_ (↑, ↓ and “constant” denote an increase, a decrease and an absolute slope below 0.1, respectively; Fig. S3). †: *θ*_*F*_ = 1.25 used as the high fishing scenario because of near-collapse at *θ*_*F*_ = 1.5; ‡: no high fishing scenario because of near-collapse from *θ*_*F*_ = 1.25 onwards (see Table S3). Relative values of *E*_*l*_ and *E*_*b*_ are given in Fig. S6.

Among the species in which *V*_*k*•_ remained stable, both effects were negligible in Atlantic cod, haddock and horse mackerel. In Atlantic mackerel, *E*_*b*_ and *E*_*l*_ effects were larger and variable and balanced each other.

Overall, *E*_*b*_ was positive under low fishing and negative under high fishing in all species except Atlantic mackerel, European plaice and common dab (negligible for the latter), so that fishing-induced changes in the age profile of fecundity generally reduced *V*_*k*•_. In contrast, the sign of *E*_*l*_ under a given fishing pressure differed among species: it increased *V*_*k*•_ in common dab, common sole, European plaice, Norway pout, saithe, sandeel, but decreased it in Atlantic herring and whiting.

## Discussion

*N*_*e*_ and *N*_*T*_ responded in the same direction to increasing fishing pressure in all fifteen species, declining in fourteen species and remaining stable in haddock. However, the magnitude of these responses differed, so that *N*_*e*_ /*N*_*T*_ increased in six species, decreased in three and remained stable in six (Fig. 5). As generation length *T* decreased in all species but haddock, the direction of the response of *N*_*e*_/*N*_*T*_ depended on the variance of lifetime reproductive success *V*_*k*•_ through *T*/*V*_*k*•_ in eight species, and was modified by the response of the expected adult lifespan *L*_*T*_ in the seven others. *V*_*k*•_ itself responded to two opposing effects of age truncation: the shift of deaths towards younger ages *P*_*T*_, lowering *V*_*k*•_, and the increase in reproductive disparity between ages *Q*_*T*_, raising it, driven by changes in survival *E*_*l*_ or in the age profile of fecundity *E*_*b*_ depending on the species. Fishing-induced declines in census size therefore do not necessarily translate into proportional declines in effective size and the expected increase in *N*_*e*_ /*N*_*T*_ under exploitation (Kuparinen et al., 2016; Waples, 2024) occurred in only six of the fifteen species.

**Figure 5:**
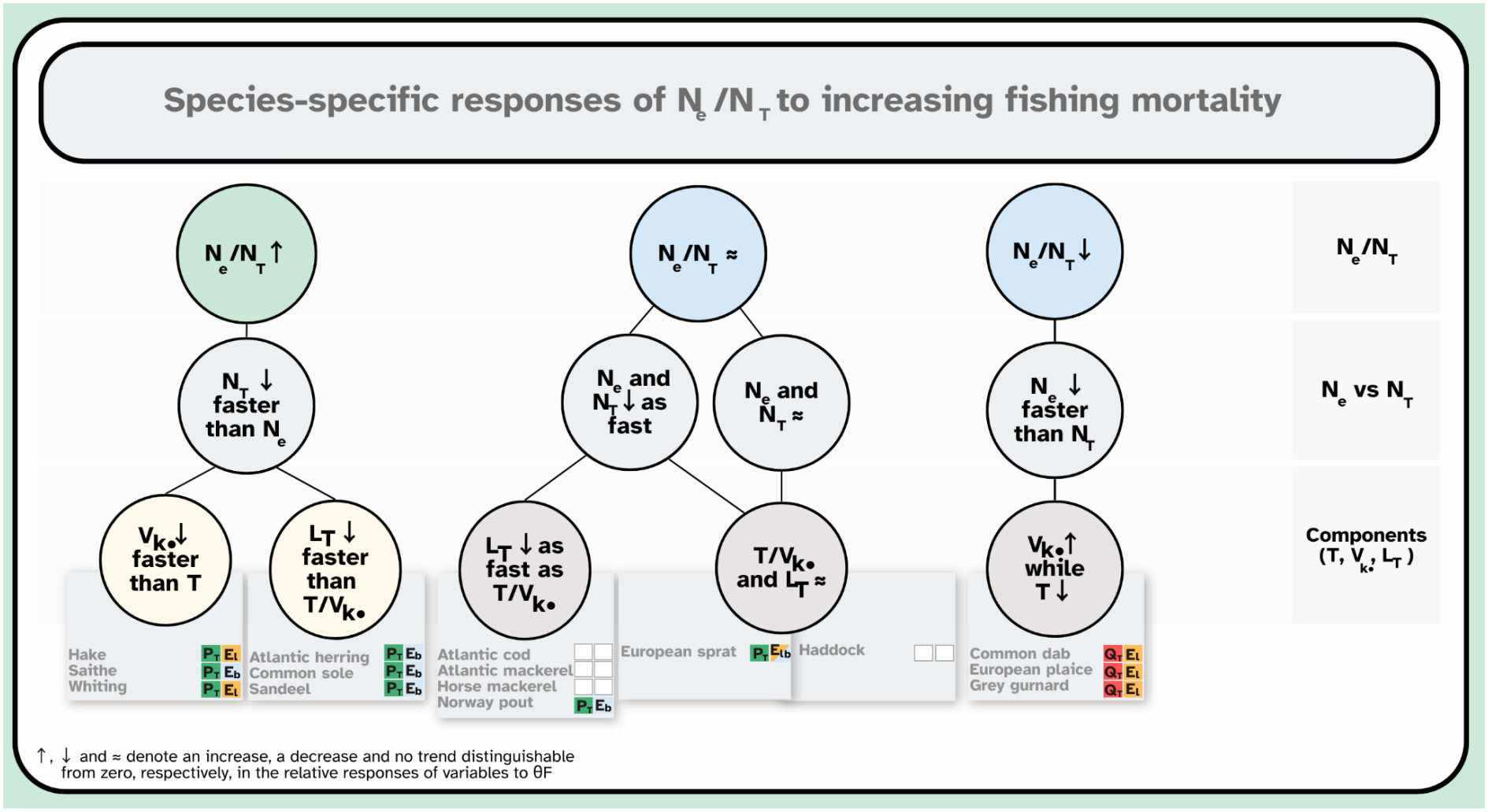
Species-specific responses of *N*_*e*_ /*N*_*T*_ to increasing fishing coefficient *θ*_*F*_ and of their underlying demographic components. Each branch starts from the response of *N*_*e*_/*N*_*T*_, which is decomposed into the responses of *N*_*e*_ and *N*_*T*_ and then into those of its components (*T*/*V*_*k*•_ and *L*_*T*_, Eq. 4). Species are listed under the terminal node that describes them. For each species, badges indicate the dominant effect on *V*_*k*•_ in the Kitagawa decomposition (*P*_*T*_: age-at-death effect; *Q*_*T*_: reproductive-disparity effect) and in the counterfactual decomposition (*E*_*l*_: survival effect; *E*_*b*_: fecundity effect) under high fishing or under low fishing pressure for species without a high fishing scenario (Atlantic cod, grey gurnard and hake). Blank squares: effects approximately equal, negligible or not interpretable. ↑, ↓ and ≈ denote an increase, a decrease and an absolute slope below 0.1, respectively, in the relative responses of variables to *θ*_*F*_. Green and yellow nodes show the responses to *θ*_*F*_ expected from the literature (*N*_*e*_ /*N*_*T*_ increasing because *N*_*T*_ declines faster than *N*_*e*_); blue and grey nodes show the other responses observed.

### The expected increasing trend in *N*_*e*_ /*N*_*T*_ under exploitation is not the rule

Genetic drift scales with ~1/*N*_*e*_, heterozygosity being lost at a rate of ~1/(2*N*_*e*_) per generation (Allendorf et al., 2014), so that drift per generation increased or remained constant in all species, as *N*_*e*_ declined or was insensitive with increasing fishing pressure. As *T* also decreased, drift per unit of time (~1/(2*N*_*e*_*T*)), increased even more, since *N*_*e*_ alone cannot predict the loss of heterozygosity over calendar time (Allendorf and Ryman, 2026). These responses to exploitation are consistent with the lower genetic diversity of overexploited fish populations, whose allelic richness is on average 12% lower according to a meta-analysis (Pinsky and Palumbi, 2014), with the low *N*_*e*_ of the overexploited giant sea bass (Chabot et al., 2015), and with the sustained genetic diversity in some exploited species (Montes et al., 2016; Poulsen et al., 2006). Contrarily to *N*_*e*_/*N*_*T*_, *N*_*e*_ alone does not tell whether drift increases more or less than abundance declines. This matters for a precautionary approach to the conservation of exploited populations: as long as *N*_*e*_/*N*_*T*_ does not decrease, the decline in *N*_*T*_ provides an upper limit for the decline in *N*_*e*_ (Kuparinen et al., 2016; Waples, 2024), but when it does, abundance-based management underestimates the genetic risk.

Empirical time-series of *N*_*e*_ /*N*_*T*_ under increased mortality, including exploitation, are scarce and suggest increasing or approximately stable ratios, without excluding the possibility of a decrease (Cuveliers et al., 2011; Dowling et al., 2014; Hauser et al., 2002). This agrees with the prediction that increased adult mortality raises *N*_*e*_ /*N*_*T*_ (Waples, 2024). In an eco-genetic model of North Sea cod, census size declined four times faster than *N*_*e*_ under fishing, whereas *N*_*e*_ declined at the same pace as recruitment and the number of mature individuals (Marty et al., 2015). Using a different eco-genetic model parameterised for Newfoundland cod, Kuparinen et al. (2016) traced the increase in *N*_*e*_/*N*_*T*_ to the demographic effects of increased adult mortality. With our multispecies model, all three possible trends in *N*_*e*_/*N*_*T*_ emerged, showing that *N*_*e*_ /*N*_*T*_ response are more diverse than monospecific model expectations In hake, saithe and whiting, the increase in *N*_*e*_ /*N*_*T*_ originated from *V*_*k*•_ decreasing faster than *T*, as proposed by Waples (2024). Thereby, *T*/*V*_*k*•_ increased with *θ*_*F*_, as in the life-table manipulations of Kuparinen et al. (2016) and under constant vital rates (Waples, 2016) (Fig. 5). The decline in *V*_*k*•_ itself resulted from the shift of deaths towards younger ages *P*_*T*_, outweighing the change in reproductive disparity *Q*_*T*_. In contrast, in Atlantic herring, common sole and sandeel, *N*_*e*_/*N*_*T*_ increased because the expected adult lifespans *L*_*T*_ decreased faster than *T*/*V*_*k*•_ with *θ*_*F*_. For common sole, this increase agrees in direction with the empirical one reported for North Sea sole, where *N*_*e*_ remained stable while *N*_*T*_ declined (Cuveliers et al., 2011). Overall, age truncation slowed the decline in *N*_*e*_ relative to *N*_*T*_ by making reproductive success more even among the remaining adults (lower *V*_*k*•_) and by shortening adult lifespan (lower *L*_*T*_).

*N*_*e*_ /*N*_*T*_ decreased in three species when *N*_*e*_ decreased faster than *N*_*T*_ with *θ*_*F*_ (Fig. 5), driven by an increase in *V*_*k*•_: in common dab, European plaice and grey gurnard, the increase in reproductive disparity between ages *Q*_*T*_ outweighed the shift of deaths towards younger ages *P*_*T*_. *T* and *V*_*k*•_ changed in opposite directions, whereas they changed in the same direction and partly canceled out in some of the previous cases as in Kuparinen et al. (2016). In such cases, *N*_*T*_ no longer bounds the decline in *N*_*e*_ : in European plaice, for instance, we found that *N*_*e*_ declined by about 24 % and *N*_*T*_ by about 13 % at *θ*_*F*_ = 1.5 (Table S3).

*N*_*e*_/*N*_*T*_ ratio remained stable with *θ*_*F*_, through different combinations of demographic responses: either both *N*_*e*_ and *N*_*T*_ remained constant or both decreased at the same pace, as *T*/*V*_*k*•_ remained constant or *T*/*V*_*k*•_ decreased but *L*_*T*_ decreased as fast, thus stabilising the ratio *N*_*e*_/*N*_*T*_ (Fig. 6).

The range of possible *N*_*e*_ /*N*_*T*_ responses to exploitation is therefore broader than expected from a single life table because *V*_*k*•_, *T* and *L*_*T*_ responded to fishing in different directions and to different degrees among species. Specifically, in the three species where *N*_*e*_/*N*_*T*_ decreased, *V*_*k*•_ increased while *T* decreased, so that *T*/*V*_*k*•_ decreased without being offset by the decrease in *L*_*T*_.

### Age truncation, compensatory recruitment and fecundity plasticity shape the response of *N*_*e*_ /*N*_*T*_

Because both *N*_*e*_ and *N*_*T*_ scale linearly with *N*_*α*_, recruitment affects neither *N*_*e*_ /*N*_*T*_ nor *V*_*k*•_(Eqs. 2 and 4; Waples, 2016), which depends only on the distribution of ages at death *l*_*x*_ − *l*_*x*+1_ and on the age-specific squared deviations in lifetime reproductive success 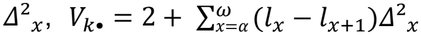 (Eqs. 2 and 5).

In demographic models with a fixed age profile of fecundity, increasing adult mortality reduces both *T* and *V*_*k*•_, which partly offset each other in *N*_*e*_, whereas *L*_*T*_, and hence adult abundance, declines directly, so that *N*_*e*_/*N*_*T*_ increases (Kuparinen et al., 2016; Waples, 2016). Adult lifespan, together with age at maturity, is indeed a major determinant of *N*_*e*_/*N*_*T*_ across species (Waples et al., 2013) and the three species for which *N*_*e*_ /*N*_*T*_ increased through a decline in *L*_*T*_ followed this expectation. Because *V*_*k*•_ depends on the mean of squared deviations in lifetime reproductive success *Δ*^2^_*x*_ weighted by the distribution of ages at death *l*_*x*_ − *l*_*x*+1_, survival affects it both directly, by shifting the distribution of ages at death, and indirectly, by altering *Δ*^2^_*x*_ through the rescaling of birth rates required to keep population size constant (Waples et al., 2011), which widens differences in lifetime reproductive success between ages when survival declines. In contrast, changes in fecundity affect only the latter. The expected decline in *V*_*k*•_ under exploitation (Waples, 2024) thus implies that the shift of deaths towards younger ages outweighs the increase in reproductive disparity, which was not the case in three of our species.

Combining the two decompositions of Sections 3 and 4 of the Results at high fishing pressure, the survival- and fecundity-driven parts of the reproductive-disparity effect *Q*_*T*_ can be approximated as *Q*_*T,l*_ = *E*_*l*_ − *P*_*T*_ and *Q*_*T,b*_ = *E*_*b*_, respectively, with *Q*_*T*_ = *Q*_*T,l*_ + *Q*_*T,b*_. They reveal three situations among the eleven species in which *V*_*k*•_ responded to fishing pressure. First, in the three species in which *N*_*e*_/*N*_*T*_ decreased (common dab, European plaice and grey gurnard (under low fishing)), the survival-driven reproductive disparity outweighed the age-at-death effect (e.g. *P*_*T*_ = −0.65 and *Q*_*T,l*_ = 0.83 in European plaice under high fishing) and *Q*_*T,b*_ was negligible, so that survival changes alone increased *V*_*k*•_. Second, among species in which *N*_*e*_/*N*_*T*_ increased, the age-at-death effect dominated in hake and whiting (e.g. *P*_*T*_ = −0.14 and *Q*_*T,l*_ = 0.01 in whiting), so that survival changes alone decreased *V*_*k*•_. Third, in saithe, however, the two components of the survival effect nearly cancelled out (*P*_*T*_ = −0.53 and *Q*_*T,l*_ = 0.55), and the fecundity-driven reduction in reproductive disparity (*Q*_*T,b*_ = −0.20) shifted the balance towards a decrease in *V*_*k*•_ and thus an increase in *N*_*e*_/*N*_*T*_. As in Atlantic herring, common sole, European sprat, Norway pout and sandeel, fecundity changes *Q*_*T,b*_ thus did not strengthen the age-at-death effect (*P*_*T*_) but reduced the reproductive disparity that survival changes (*Q*_*T,l*_) could have generated otherwise.

The survival-driven increase in reproductive disparity *Q*_*T,l*_ arises because, under the assumption of constant population size, the fishing-induced decline in adult survival raises the rescaled birth rates *b*′_*x*_ by construction, and thus, by the same factor at all ages. As 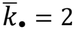 remains fixed, this inflation increases *Δ*^2^_*x*_ at old ages, where 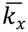 already exceeds the mean, and reduces it at young ages, where 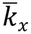 lies below it. This uniform rescaling reflects the reproductive compensation required for persistence under lower survival and can be interpreted as a density-dependent increase in the number of recruits per spawner, which compensates for lower adult survival independently of parental age. Whether the resulting increase in reproductive disparity *Q*_*T,l*_ outweighs the effect of the shift of deaths towards younger ages *P*_*T*_ depends on the age profiles of survival and fecundity. Under constant adult survival, no terminal age and fecundity proportional to age, the shift of deaths dominates the global survival effect *E*_*l*_ = *Q*_*T,l*_ + *P*_*T*_, so that *V*_*k*•_ declines with increasing mortality (Waples, 2016), but not necessarily when fecundity increases more steeply with age, when the increase in mortality varies with age, or when all survivors die at a terminal age, conditions met to varying degrees in our simulations.

Conversely, the fecundity effect *E*_*b*_ reduced *V*_*k*•_ under increasing pressure in most species (Results, Section 4). Because birth rates are rescaled, a proportional change in fecundity at all ages leaves *V*_*k*•_ unchanged, so that this effect arises only from changes in the shape of the age profile of fecundity. By reducing the density of the focal species, fishing increases per capita food intake and accelerates growth. Faster-growing individuals mature earlier, and young adults gain proportionally more fecundity than older ones, which are closer to their asymptotic size, while earlier maturation diverts energy from growth to reproduction (Morell et al., 2023; Quince et al., 2008). The age profile of fecundity therefore flattens, individuals dying young accumulate a larger share of the cohort’s reproductive success, and disparity among ages decreases (Fig. S7). Similar density-dependent changes were found in eco-genetic models of cod (Kuparinen et al., 2016; Marty et al., 2015), although whether these changes arise from intraspecific density dependence or from changes in predation and food availability within the community cannot be determined from our simulations. European plaice and common dab were the only species in which the fecundity effect (*E*_*b*_) increased *V*_*k*•_ under high fishing, suggesting that fecundity gains were concentrated at older ages (Fig. S7); the reasons for this exception remain to be explored.

### Contributions and limits of a multispecies eco-genetic approach

Unlike monospecific demographic and eco-genetic models, which rely on fixed, single-species life tables or prescribed predation and recruitment (Kuparinen et al., 2016; Marty et al., 2015; Waples, 2024, 2016), OSMOSE lets predation mortality, growth, maturation and fecundity emerge from size-based trophic interactions and individual bioenergetics in a multispecies setting (Morell et al., 2023).

The response of the community to the decline of the focal species, through changes in predation and food availability, fed back on the focal species’ survival, growth, maturation and fecundity. Notably, the fecundity effect that reduced *V*_*k*•_ under high fishing in most species and set the direction of its response in common sole, European sprat, Norway pout, saithe and sandeel, where changes in survival alone could have pushed *V*_*k*•_ the other way, emerged from bioenergetics. Conversely, in the three species where *N*_*e*_/*N*_*T*_ decreased, the increase in *V*_*k*•_ was driven by changes in survival. The respective contributions of species’ life histories and of community feedbacks to these responses cannot, however, be easily isolated with our simulations, which would require holding the community fixed.

The configuration used here, although parameterised for the North Sea, therefore serves as a virtual laboratory rather than a forecast of the effective population size trajectories of North Sea stocks. Our focus is not on the response of any particular species, whose drivers could not be fully isolated, but on the diversity of responses arising across contrasting life histories and on the demographic rules that govern them, which follow from Eq. 4 whatever the source, life history or community feedback, of the underlying changes in survival and fecundity.

### Limitations and Perspectives

#### Age-specific reproduction

The within-age component of *V*_*k*•_ equals 2 (Eq. 2), based on the assumption that reproductive success varies randomly among individuals of the same age. Marine fish, however, often display overdispersed reproductive success even within age classes, through sweepstakes recruitment, family-correlated survival of early life stages or persistent individual differences in reproductive output (Hedgecock, 1993; Waples, 2016, 2002), which contributes to the low *N*_*e*_/*N*_*T*_ often observed (Cuveliers et al., 2011; Hedgecock and Pudovkin, 2011; Montes et al., 2016; Waples, 2002). Overdispersion would primarily lower the level of *N*_*e*_/*N*_*T*_, but its effect on the response of *N*_*e*_/*N*_*T*_ to fishing depends on how it varies with age. A constant overdispersion factor *φ* increases *V*_*k*•_ by a fixed amount (Waples, 2016), which would dampen the relative contribution of *V*_*k*•_ to the response of *N*_*e*_/*N*_*T*_ and leave more weight to *T* and *L*_*T*_. If overdispersion varies with age *φ*_*x*_, the within-age component of *V*_*k*•_ becomes 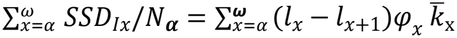 and responds to fishing through the same two opposing effects as the between-age component 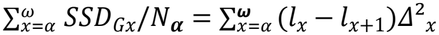 the shift of deaths towards younger ages and the inflation of *k*_*x*_ at old ages. Testing these mechanisms, for instance by representing family-correlated survival in OSMOSE, would require computing *V*_*k*•_ from the realised number of recruits per parent rather than from age-specific fecundity (Waples, 2002). Two processes acting on the age profile of fecundity and hence the between-age component of *V*_*k*•_ were not modelled. First, maternal effects, whereby older females produce offspring of higher quality (Hixon et al., 2014), would steepen this profile, amplifying both the effect of the shift of deaths towards younger ages and the compensatory increase in reproductive disparity, so that their net effect on *V*_*k*•_ under fishing cannot be predicted a priori. Second, fishing-induced evolution towards earlier maturation and higher reproductive investment (Marty et al., 2015) may have ambiguous consequences for *N*_*e*_/*N*_*T*_, since it shortens generation length but also increases the number of recruits reaching maturity and their fecundity. However, it affected the increase of *N*_*e*_ /*N*_*T*_ only quantitatively in the Newfoundland cod eco-genetic model, because the relaxation of density dependence already advanced maturation (Kuparinen et al., 2016). Since such density-dependent plasticity is represented in OSMOSE, our simulations likely capture the main short-term component of these changes; the longer-term evolutionary interplay with community feedbacks could be explored with the genetic sub-module of OSMOSE (Morell et al., 2026).

OSMOSE represents species as simultaneous hermaphrodites with panmictic reproduction, whose bioenergetic and life-history traits are parameterised from female data (Morell et al., 2023), thereby ignoring sexual dimorphism. Sex-specific vulnerability to fishing could modify sex-specific vital rates and skew the adult sex ratio, increasing *V*_*k*•_ (Nunney, 1993; Wright, 1931). A sex-ratio bias arising from survival, however, affects *N*_*e*_ much less than one arising from recruitment (Nunney, 1993), and skewed sex ratios generally affect *N*_*e*_/*N*_*T*_ modestly compared with overdispersed reproductive success (Waples, 2024). Sexual dimorphism could nonetheless be represented in OSMOSE to quantify these effects, for instance by using the genetic sub-module (Morell et al., 2026) with male and female genomes coding for sex-specific trait values.

#### Age-specific survival

Modelled selectivity curves combined those of various fishing gears targeting each species (Fig. S1; ICES, 2022) and were thus not standardised. This precluded a strict comparison of the magnitude of the *N*_*e*_/*N*_*T*_ responses across species but not the identification of contrasting response patterns, which showed no correspondence with selectivity type. Sigmoid or knife-edge selectivity, which concentrates fishing mortality on the largest and oldest individuals (e.g. trawling), is expected to magnify the increase in *N*_*e*_/*N*_*T*_ by reinforcing the age-at-death effect (*P*_*T*_), i.e., by truncating the accumulation of high lifetime reproductive success at old ages (Waples, 2024). In our framework, however, the stronger decline in survival at old ages would also amplify the survival-driven increase in reproductive disparity (*Q*_*T,l*_), so that the selectivity net effect on *N*_*e*_/*N*_*T*_ cannot be predicted a priori. In comparison, Gaussian selectivity, which spares the largest individuals (e.g. gillnets) would weaken both effects (*P*_*T*_ and *Q*_*T,l*_) as it would limit the shift of deaths towards younger ages. Configurations of OSMOSE in which all species share the same selectivity curve would be needed to test these predictions.

Finally, the method of Waples et al. (2011) assumes a population of constant size with a stable age structure. Birth rates were therefore rescaled to the population that would persist under the age-specific survival of each scenario, and our estimates are best interpreted as the *N*_*e*_ that such a population would have with these vital rates (Kuparinen et al., 2016). This rescaling, which imposes stationarity, underlies the survival-driven increase in reproductive disparity (*Q*_*T,l*_) described above and represents the density-dependent increase in the number of recruits per spawner required for persistence under a given survival schedule. Our conclusions, however, rest on the patterns of response of *N*_*e*_ /*N*_*T*_ and of its components to fishing pressure *θ*_*F*_ rather than on the absolute values of *N*_*e*_, and several lines of evidence suggest that the estimation of these patterns should be robust. The framework remains accurate for populations increasing or declining at a constant rate (Felsenstein, 1971) and is robust to demographic stochasticity down to *N*_*e*_ of a few hundred (Waples et al., 2011). In addition, cohorts were analysed 70 to 80 years after *θ*_*F*_ changed, once populations had reached a new dynamic equilibrium, and near-collapsed populations (Table S3) were excluded from the analyses of *N*_*e*_ components.

#### Implications for conservation and fisheries management

The responses of *N*_*e*_ and *N*_*T*_ to fishing pressure may depend not only on the absolute fishing mortality rate *F*, but also on its level relative to the fishing mortality rate that produces the maximum sustainable yield *F*_*MSY*_, i.e. on the sustainability of the fishery. Sustainably exploited species (*F* ≤ *F*_*MSY*_) maintain a biomass above that producing the maximum sustainable yield, whereas in overexploited ones (*F* > *F*_*MSY*_) equilibrium biomass and yield decline, eventually producing fewer recruits. Using species-specific *F*_*MSY*_ values estimated with the North Sea configuration of OSMOSE (Cottrant et al., in prep), we related the responses of *N*_*e*_, *N*_*T*_ and *N*_*e*_/*N*_*T*_ to *θ*_*F*_ to *F*/*F*_*MSY*_ at the baseline scenario (Fig. S8). The absolute slopes of the relative responses of *N*_*e*_ and *N*_*T*_ (Table 2) increased with *F*/*F*_*MSY*_, being below 1 when *F* ≤ *F*_*MSY*_ and above 1 when *F* > *F*_*MSY*_. This is partly because *θ*_*F*_ scales a larger absolute mortality in more heavily exploited species. In contrast, neither the slope nor the type of *N*_*e*_/*N*_*T*_ response (constant, negative, positive) was related to *F*/*F*_*MSY*_, suggesting that the sustainability status of a fishery neither accelerates nor slows the change in *N*_*e*_ relative to *N*_*T*_.

An increase in *N*_*e*_/*N*_*T*_ with fishing pressure is reassuring, as the proportional reduction in *N*_*e*_ is then smaller than that in census size, so that the decline in abundance provides an upper limit for the decline in effective size (Kuparinen et al., 2016). A decrease in *N*_*e*_/*N*_*T*_ is, in contrast, alarming, as genetic diversity may then be lost faster than abundance. Its occurrence in one in five modelled species suggests that such cases may not be uncommon among exploited species. In large populations, the resulting loss of genetic diversity may remain small over decades: in the eco-genetic model of North Sea cod, neutral heterozygosity declined by less than 1% over a century of intense fishing, with *N*_*e*_ between 3,000 and 40,000 (Marty et al., 2015). Empirical *N*_*e*_/*N*_*T*_ ratios in marine fish can, however, be several orders of magnitude lower than in models (Hauser et al., 2002), so that *N*_*e*_ may be small even in abundant populations.

We therefore encourage monitoring *N*_*e*_/*N*_*T*_ in many exploited species, following the recommendations of Palstra and Fraser (2012): defining *N*_*T*_ as the number of mature adults, adapting sampling schemes to overlapping generations, for instance by sampling consecutive cohorts, and reporting the uncertainty of both *N*_*e*_ and *N*_*T*_. Time series of genetic estimates of *N*_*e*_/*N*_*T*_ have already been used to evaluate the genetic outcomes of conservation strategies (Dowling et al., 2014). Estimating *N*_*e*_ in large marine populations remains challenging, however, as genetic estimates become imprecise and often negatively biased unless a substantial fraction of the population is sampled (Marandel et al., 2019). Life-table approaches, such as used here, offer a complementary way to estimate both *N*_*T*_ and *N*_*e*_ from the same framework when age-specific vital rates are available, and help interpret *N*_*e*_ in the context of population dynamics (Palstra and Fraser, 2012; Waples et al., 2011).

Species experiencing faster or slower increases in genetic drift than declines in abundance also show that the consequences of harvesting on *N*_*e*_/*N*_*T*_ cannot be inferred from single-species expectations. Whether they reflect species-specific life histories or community-dependent dynamics, which our simulations cannot fully disentangle, these contrasting responses call for species-specific assessments and possibly different management and monitoring designs. In particular, the ages or sizes harvested affect *N*_*e*_ /*N*_*T*_ differently depending on the species. Maintaining old age classes preserves long generation lengths and adult lifespans, and is generally advocated to conserve the reproductive contribution of big old fat fecund female fish (Hixon et al., 2014). Our results add a genetic argument: truncating old age classes increased *V*_*k*•_, and hence decreased *N*_*e*_ /*N*_*T*_, when the compensatory increase in reproductive disparity outweighed the shift of deaths towards younger ages, which a steep increase in fecundity with age favours, whereas fecundity plasticity flattening its age profile counteracted this increase. Identifying the ages or sizes whose harvest least affects *N*_*e*_/*N*_*T*_ requires a finer understanding of the age-specific contributions to lifetime reproductive success.

## Conclusions

Under increasing fishing pressure, declines in census population size did not systematically translate into proportional declines in effective size. Contrary to single-species expectations, *N*_*e*_ /*N*_*T*_ increased in only six of the fifteen species and decreased in three, in which genetic drift increased faster than abundance declined. These contrasting responses arose from fishing-induced changes in both survival and fecundity. Age truncation lowered the variance in lifetime reproductive success by removing old individuals that accumulate high reproductive success, but also raised it through a compensatory increase in reproductive disparity between ages, while fecundity plasticity, emerging from trophic interactions and individual bioenergetics, generally lowered it by flattening the age profile of fecundity. Because these effects depend on species life histories and on their ecological context, the genetic consequences of exploitation cannot be inferred from abundance alone. Monitoring effective population size alongside abundance and accounting for the age structure of exploited populations should therefore be considered in fisheries management.

## Supporting information

Supplementary_material_Genetic_drift_BioRXiv

## Acknowledgement

MB was supported by a PhD grant from Ifremer. MB and YJS were supported by the Horizon Europe research and innovation programme under grant agreement No 101213933 (Inspiri). FM was supported by the European Union’s Horizon 2020 Research and Innovation programme under grant agreement No 101059823 (B-USEFUL). YJS and BE acknowledge funding support from the Biodiversa and Belmont Forum project SOMBEE (BiodivScen ERA-Net COFUND programme, ANR contract No ANR-18-EBI4-0003-01) and from France Filière Pêche under grant agreement No PH/2022/10 (ADAPT). YJS was also funded through the European Union’s Horizon 2020 research and innovation programme under grant agreement No 869300 (FutureMARES), the Horizon Europe research and innovation programme under grant agreement No 101060072 (ActNow), and the Pew fellows program in Marine Conservation at the Pew Charitable Trusts. BE acknowledges co-funding by the European Union under grant agreement No 101059915 (BIOcean5D). Views and opinions expressed are, however, those of the authors only and do not necessarily reflect those of the European Union. Neither the European Union nor the granting authority can be held responsible for them. The authors would like to thank the Pôle de Calcul et de Données Marines (PCDM) for providing access to their DATARMOR computing resources (https://wwz.ifremer.fr/pcdm/Equipement).

During the preparation of this manuscript, the authors used Claude (Anthropic) to assist with language editing, including sentence-level rewording, correction of grammatical errors, and harmonisation of notation across the text. All AI-assisted revisions were reviewed, verified, and approved by the authors, who take full responsibility for the content of the publication.

## Data Availability Statement

Raw data and scripts used in this study are freely available in the GitHub repository https://anonymous.4open.science/r/Effective-population-size-analysis-with-OSMOSE-60D5/.

