## Supplementary_material_Genetic_drift_BioRXiv for "Genetic drift can increase faster than abundance declines in harvested fish communities"

*Table S1: Species common and scientific names*

| **Common name** | **Scientific name** |
| --- | --- |
| Atlantic cod | *Gadus morhua*  Linnaeus, 1758 |
| Atlantic herring | *Clupea harengus*  Linnaeus, 1758 |
| Atlantic mackerel | *Scomber scombrus*  Linnaeus, 1758 |
| Common dab | *Limanda limanda*  (Linnaeus, 1758) |
| Common sole | *Solea solea*  (Linnaeus, 1758) |
| European plaice | *Pleuronectes platessa*  Linnaeus, 1758 |
| European sprat | *Sprattus sprattus*  (Linnaeus, 1758) |
| *Grey gurnard* | *Eutrigla gurnardus*  (Linnaeus, 1758) |
| *Haddock* | *Melanogrammus aeglefinus*  (Linnaeus, 1758) |
| *Hake* | *Merluccius merluccius*  (Linnaeus, 1758) |
| *Horse mackerel* | *Trachurus trachurus*  (Linnaeus, 1758) |
| *Norway pout* | *Trisopterus esmarkii*  (Nilsson, 1855) |
| *Saithe* | *Pollachius virens*  (Linnaeus, 1758) |
| *Sandeel* | *Ammodytes spp.*  Linnaeus, 1758 |
| Whiting | *Merlangius merlangus*  (Linnaeus, 1758) |

*Figure S1: Size-dependent fishing mortality curve per species*

Size-dependent fishing mortality for the five scenarios is obtained for each species as the size-selectivity curve $q(s)$ multiplied by the fishing coefficient $\theta_{F}\epsilon\{0.5; 0.75; 1; 1.25; 1.5\}$.
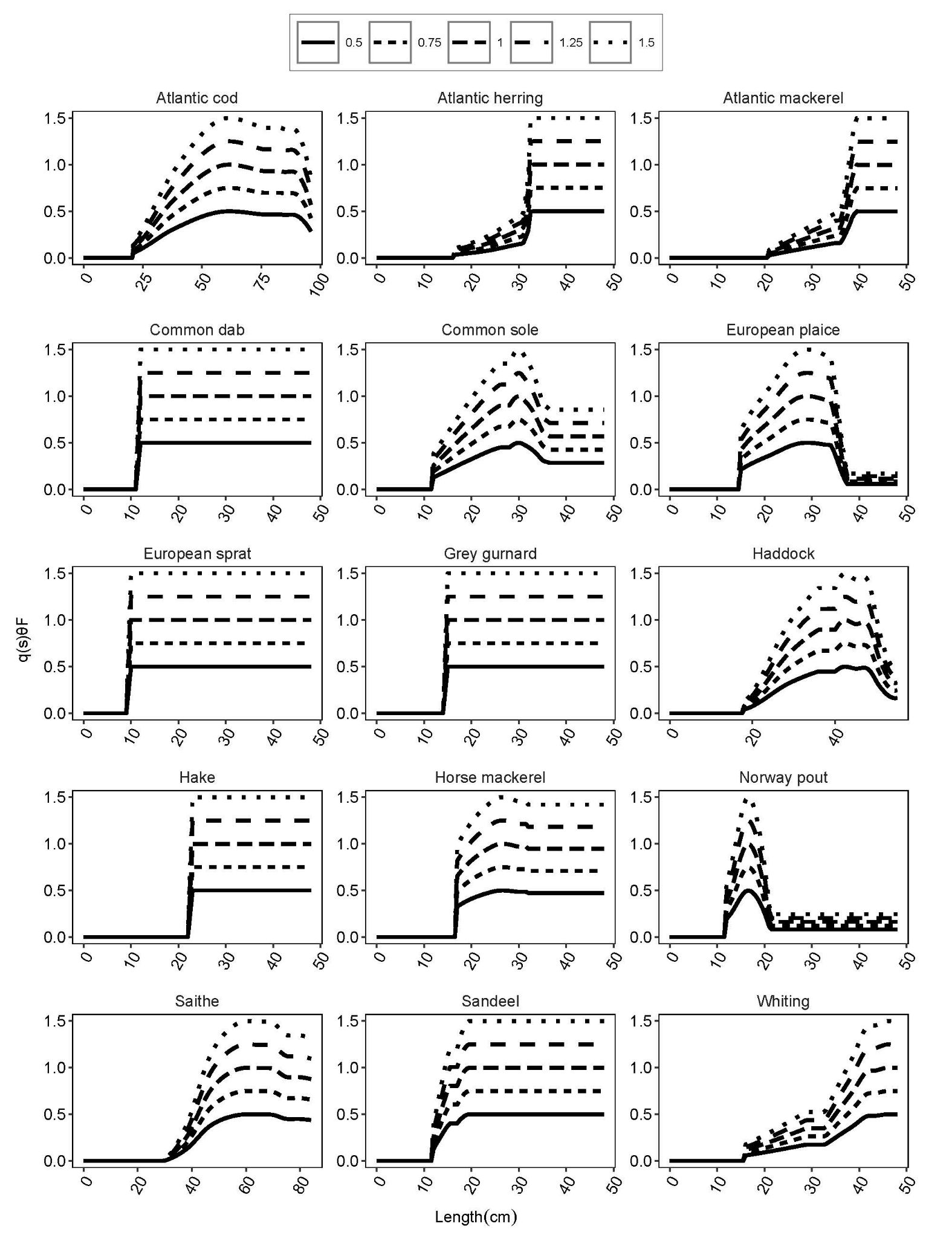

Table S2: Fraction of deaths at terminal age, $\omega$

Mean number of deaths at age $\omega$*,* divided by the number of adult recruits $N_{\alpha}$, shown for each species and for fishing coefficients $\theta_{F}$ ∈ {0.5, 0.75, 1, 1.25, 1.5}. Death fractions were averaged over cohorts born in years 150 to 160 per replicate, species and $\theta_{F}$, and subsequently averaged arithmetically across the 20 replicates. An underestimated terminal age ω would act as an early truncation of the age structure and bias $N_{e}$ estimates. The fraction of adult recruits dying at ω was negligible in all species.

| **θF** | **Atlantic cod** | **Atlantic herring** | **Atlantic mackerel** | **Common dab** | **Common sole** | **European plaice** | **European sprat** | **Grey gurnard** | **Haddock** | **Hake** | **Horse mackerel** | **Norway pout** | **Saithe** | **Sandeel** | **Whiting** |
| --- | --- | --- | --- | --- | --- | --- | --- | --- | --- | --- | --- | --- | --- | --- | --- |
| **0.5** | 1.6209E-04 | 5.5218E-03 | 1.0498E-05 | 3.5981E-02 | 1.1081E-03 | 4.5289E-02 | 4.2234E-03 | 2.4922E-02 | 2.8979E-06 | 8.8855E-04 | 1.1070E-02 | 8.7337E-03 | 7.0841E-06 | 1.0692E-04 | 2.4914E-03 |
| **0.75** | 8.4211E-05 | 3.0311E-03 | 1.9419E-07 | 2.6771E-02 | 6.3374E-04 | 2.9601E-02 | 2.8940E-03 | 6.5539E-03 | 2.3570E-06 | 3.8570E-04 | 8.6612E-03 | 5.2380E-03 | 5.9767E-07 | 5.2981E-06 | 7.8254E-04 |
| **1** | 4.0288E-05 | 1.5169E-03 | 9.1303E-10 | 1.9996E-02 | 3.3754E-04 | 1.9895E-02 | 1.9675E-03 | 8.2177E-04 | 1.8940E-06 | 1.4780E-04 | 6.9431E-03 | 3.1021E-03 | 6.1256E-10 | 2.2089E-07 | 2.5101E-04 |
| **1.25** | 0 | 7.0233E-04 | 0 | 1.4529E-02 | 1.9590E-04 | 1.3301E-02 | 1.3324E-03 | 1.8942E-04 | 1.5591E-06 | 0 | 5.1666E-03 | 2.0295E-03 | 0 | 4.9395E-09 | 7.9669E-05 |
| **1.5** | 0 | 3.1199E-04 | 0 | 1.1004E-02 | 1.1106E-04 | 9.7108E-03 | 8.4553E-04 | 4.9470E-05 | 1.2559E-06 | 0 | 4.1699E-03 | 1.2778E-03 | 0 | 2.9698E-12 | 1.8628E-05 |

Table S3: Census population size (N_T_) and Effective population size (N_e_) response to increased exploitation

Mean percentage change (± SD across the 20 replicates) in census (N_T_) and effective (N_e_) population sizes relative to the $\theta_{F}$ = 1 scenario, shown for each species and for fishing coefficients $\theta_{F}$ ∈ {0.5, 0.75, 1, 1.25, 1.5}. Decreases of more than 90 % in abundance i.e. near-collapse, are indicated in bold. Populations of fewer than 100 individuals, indicating a collapse in population size for all replicates, are noted NA.

|  | **Atlantic cod** | | **Atlantic herring** | | **Atlantic mackerel** | | **Common dab** | | **Common sole** | | **European plaice** | | **European sprat** | |
| --- | --- | --- | --- | --- | --- | --- | --- | --- | --- | --- | --- | --- | --- | --- |
| $\theta_{\boldsymbol{F}}$ | mean | sd | mean | sd | mean | sd | mean | sd | mean | sd | mean | sd | mean | sd |
| *Census population size* | | | | | | | | | | | | | | |
| **0.5** | 1802.07 | 22.72 | 29.13 | 0.64 | 147.03 | 2.94 | 12.2 | 0.9 | 91.57 | 1.3 | 20.32 | 0.27 | 116.03 | 5.15 |
| **0.75** | 844.62 | 11.83 | 13.74 | 0.53 | 68.48 | 1.9 | 6.23 | 1.14 | 42.76 | 1.05 | 6.73 | 0.23 | 36.38 | 2.94 |
| **1** | 0 | 0 | 0 | 0 | 0 | 0 | 0 | 0 | 0 | 0 | 0 | 0 | 0 | 0 |
| **1.25** | **-96.46** | 0.06 | -11.95 | 0.5 | -46.27 | 1 | -1.51 | 0.97 | -37.97 | 0.47 | -8.65 | 0.19 | -31.87 | 1.74 |
| **1.5** | **-99.93** | 0 | -25.49 | 0.52 | -73.73 | 0.42 | -12.75 | 0.8 | -69.48 | 0.32 | -12.99 | 0.16 | -47.58 | 1.45 |
| *Effective population size* | | | | | | | | | | | | | | |
| **0.5** | 1744.82 | 22.03 | 17.39 | 0.64 | 140.55 | 3.33 | 22.67 | 0.84 | 84.61 | 1.2 | 44.49 | 0.54 | 112.85 | 4 |
| **0.75** | 829.19 | 11.6 | 8.32 | 0.54 | 63.19 | 2.08 | 10.55 | 1.06 | 41.29 | 1.12 | 16.85 | 0.45 | 35.11 | 2.58 |
| **1** | 0 | 0 | 0 | 0 | 0 | 0 | 0 | 0 | 0 | 0 | 0 | 0 | 0 | 0 |
| **1.25** | **-96.33** | 0.07 | -7.97 | 0.57 | -46.18 | 1.06 | -5.76 | 0.71 | -34.72 | 0.55 | -15.97 | 0.32 | -31.62 | 1.57 |
| **1.5** | **-99.92** | 0 | -16.96 | 0.65 | -74.01 | 0.44 | -18.13 | 0.72 | -66.42 | 0.37 | -24.01 | 0.26 | -47.85 | 1.31 |

|  | **Grey gurnard** | | **Haddock** | | **Hake** | | **Horse mackerel** | | **Norway pout** | | **Saithe** | | **Sandeel** | | **Whiting** | |
| --- | --- | --- | --- | --- | --- | --- | --- | --- | --- | --- | --- | --- | --- | --- | --- | --- |
| $\theta_{F}$ | mean | sd | mean | sd | mean | sd | mean | sd | mean | sd | mean | sd | mean | sd | mean | sd |
| *Census population size* | | | | | | | | | | | | | | | | |
| **0.5** | 756.74 | 24.37 | 0.48 | 0.49 | 4285.21 | 77.43 | 17.07 | 3.21 | 96.78 | 4.62 | 141.68 | 1.13 | 313.58 | 6.87 | 210.6 | 3.66 |
| **0.75** | 528 | 17.7 | -3.4 | 0.43 | 2021.5 | 38.79 | -6.86 | 2.66 | 47.89 | 3.46 | 66.01 | 0.81 | 108.11 | 3.62 | 112.83 | 2.01 |
| **1** | 0 | 0 | 0 | 0 | 0 | 0 | 0 | 0 | 0 | 0 | 0 | 0 | 0 | 0 | 0 | 0 |
| **1.25** | **-97.39** | 0.11 | -4.57 | 0.46 | **-99.8** | 0.01 | -15.49 | 2.97 | -60.19 | 1.99 | -46.94 | 0.37 | -62.49 | 0.95 | -84.67 | 0.42 |
| **1.5** | **-99.9** | 0.01 | -4.18 | 0.47 | **NA** | NA | -23.54 | 2.19 | **-97.82** | 0.22 | -83.44 | 0.15 | **-97.69** | 0.12 | **-98.71** | 0.03 |
| *Effective population size* | | | | | | | | | | | | | | | | |
| **0.5** | 982.72 | 32.3 | 0.09 | 0.48 | 3314.95 | 59.71 | 20.18 | 3.29 | 95.43 | 5.09 | 106.61 | 1.02 | 245.83 | 7.58 | 165.84 | 2.22 |
| **0.75** | 611.56 | 21.24 | -2.92 | 0.44 | 1765.86 | 33.63 | -6.04 | 2.64 | 46.47 | 3.76 | 51.34 | 0.78 | 92.51 | 4.31 | 93.93 | 1.65 |
| **1** | 0 | 0 | 0 | 0 | 0 | 0 | 0 | 0 | 0 | 0 | 0 | 0 | 0 | 0 | 0 | 0 |
| **1.25** | **-97.55** | 0.1 | -3.78 | 0.47 | **-99.72** | 0.01 | -19.19 | 2.78 | -57.85 | 2.24 | -41.27 | 0.41 | -59.85 | 1.3 | -83.59 | 0.43 |
| **1.5** | **-99.91** | 0.01 | -3.08 | 0.48 | **NA** | NA | -23.44 | 2.18 | **-97.63** | 0.24 | -79.19 | 0.18 | **-97.01** | 0.17 | **-98.61** | 0.04 |

*Figure S2: Relative response of effective (N_e_), census population sizes (N_T_) and their ratio (N_e_/N_T_ ) to fishing coefficient (*$\theta_{F}$*), by species*

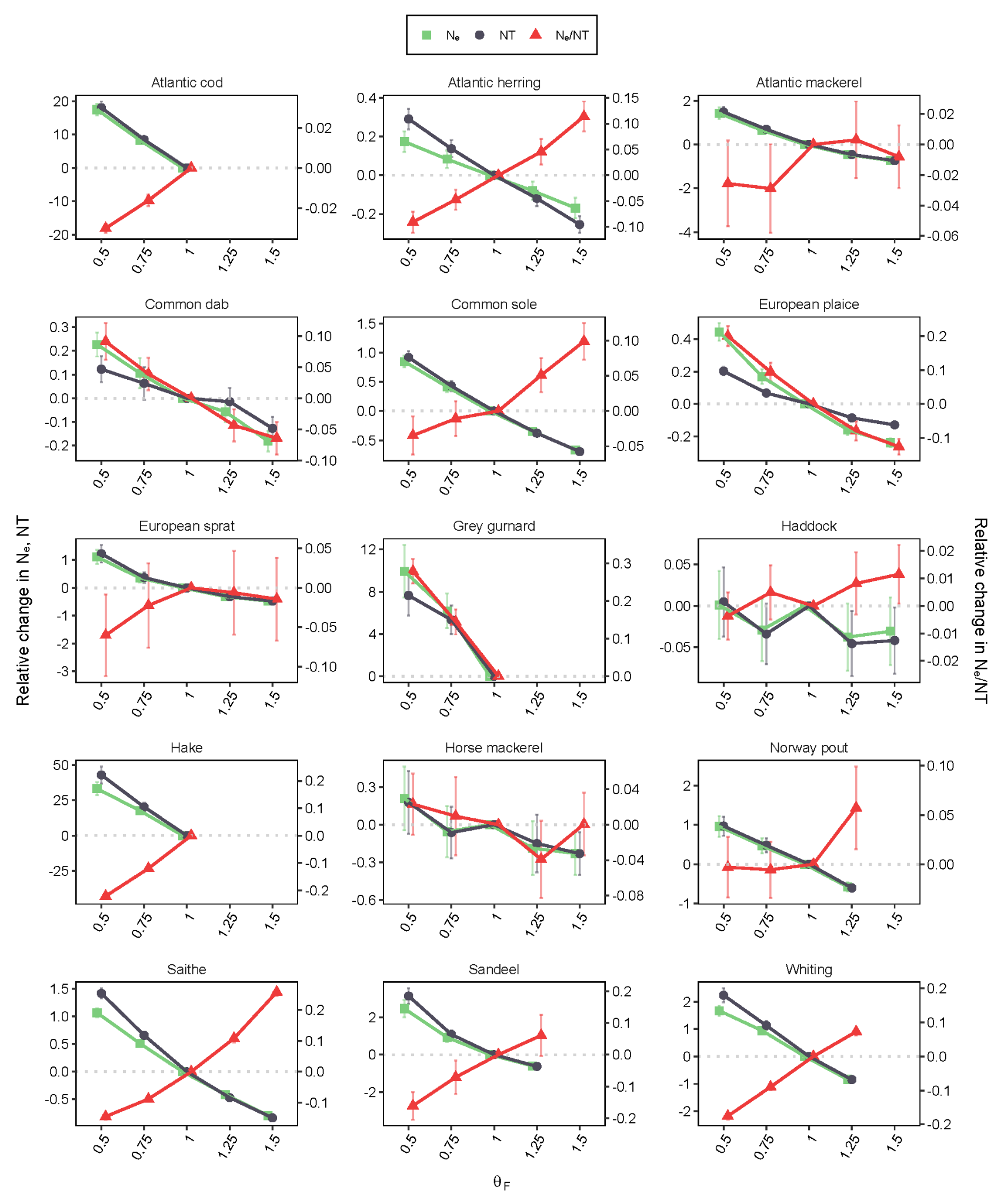
Harmonic means of *N_e_* and *N_T_* computed over cohorts born in years 150 to 160 and the resulting *N_e_/N_T_* per replicate, species and $\theta_{F}$, subsequently averaged arithmetically across the 20 replicates. Relative responses were calculated with respect to the baseline scenario $\theta_{F}=1$. Error bars indicate the 95% confidence interval across replicates. Cases of near-collapse are not shown (> 90% decrease in abundance relative to $\theta_{F}$=1; see Table S3).

*Figure S3: Relative response of generation length (T), variance in reproductive success (V_k●_ ) and their ratio (T/V_k●_) to fishing coefficient (*$\theta_{F}$*), by species*

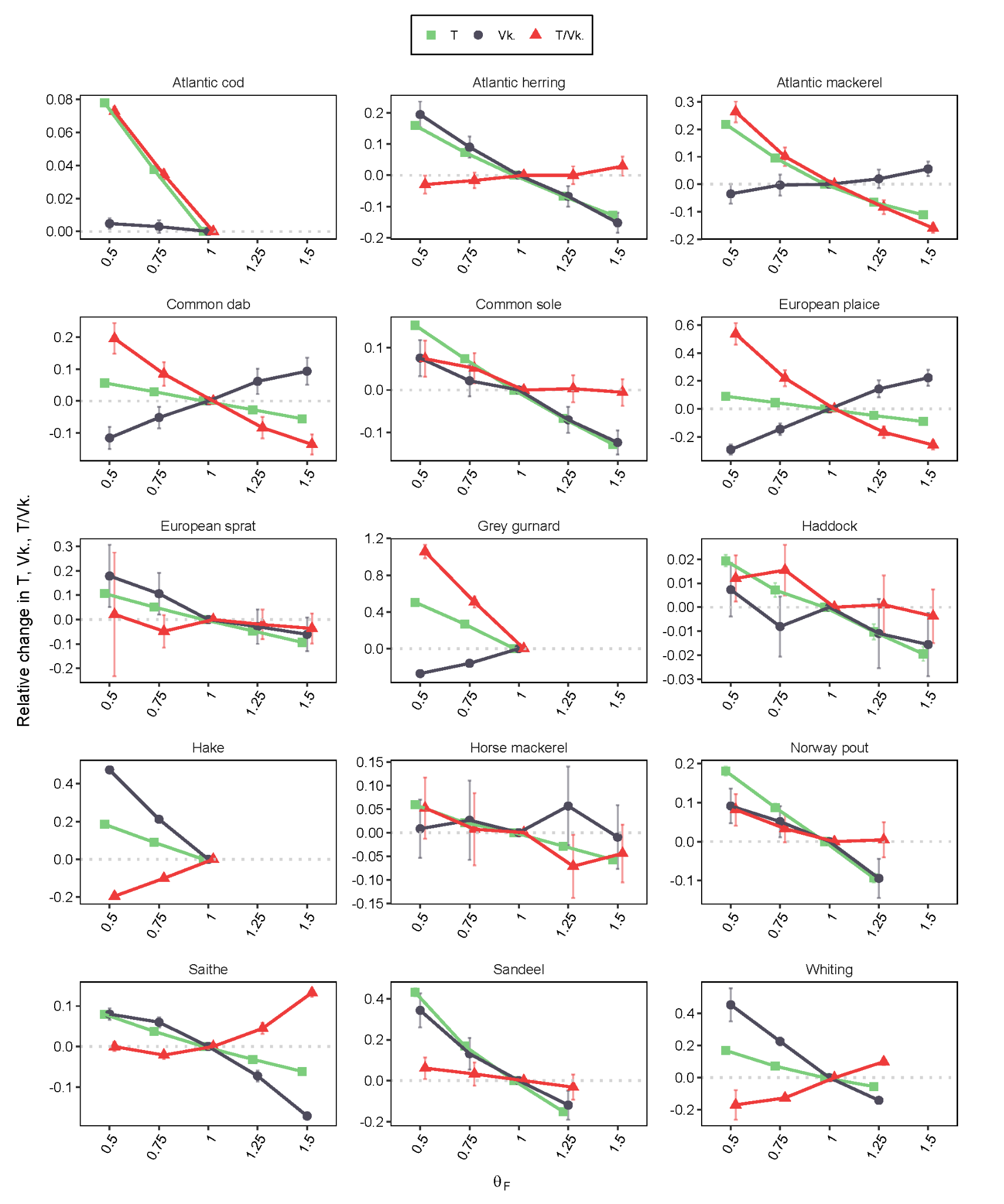
Arithmetic means of T and V_k●_ computed over cohorts born in years 150 to 160 and the resulting *T/V_k●_* per replicate, species and $\theta_{F}$, subsequently averaged arithmetically across the 20 replicates. Relative responses were calculated with respect to the baseline scenario $\theta_{F}=1$. Error bars indicate the 95% confidence interval across replicates. Cases of near-collapse are not shown (> 90% decrease in abundance relative to $\theta_{F}$=1; see Table S3).

*Figure S4: Relative response of expected adult lifespan (L_T_) and T/ V_k●_, to fishing coefficient (*$\theta_{F}$*), by species.*

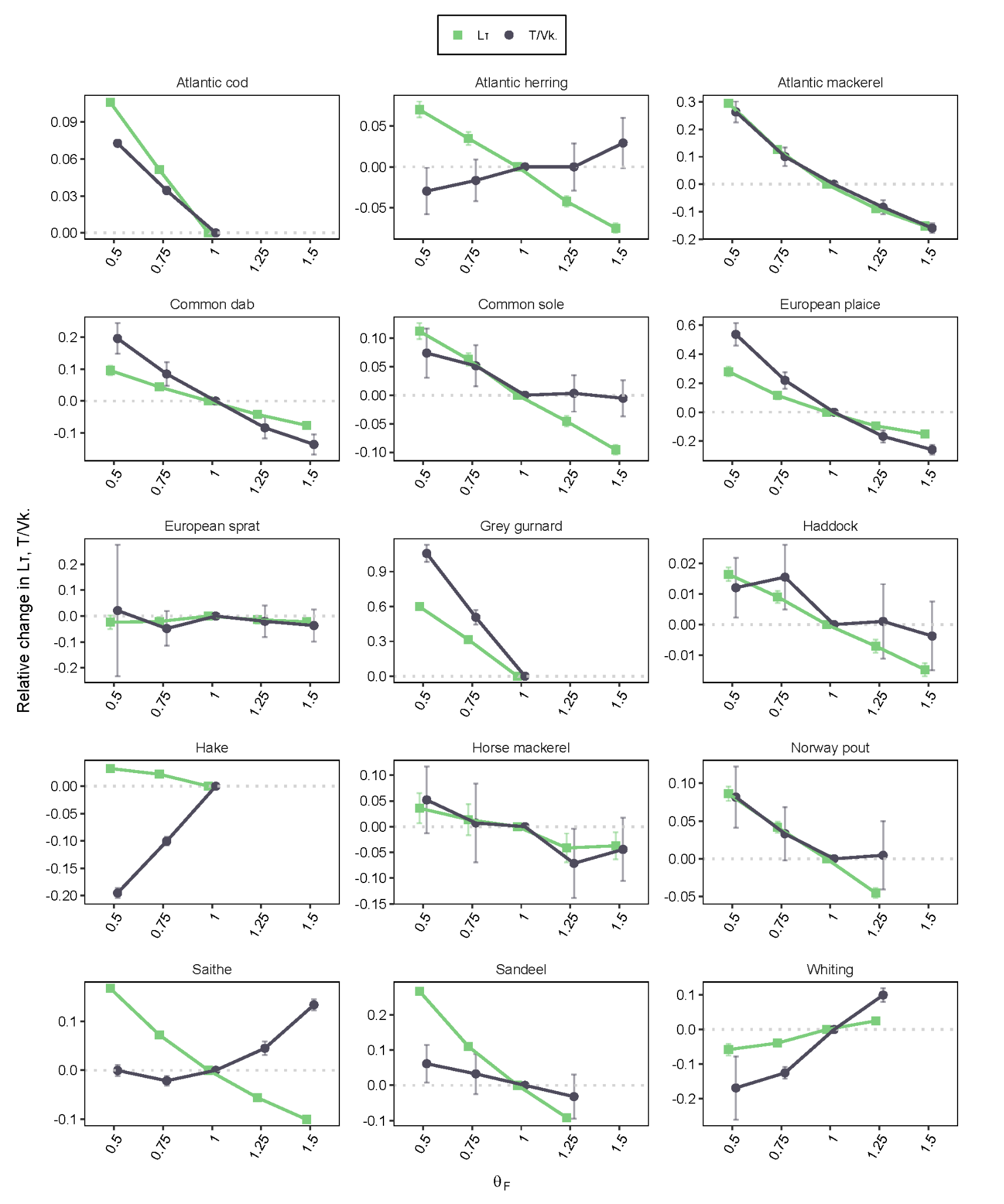
Arithmetic mean of *L*_T_ computed over cohorts born in years 150 to 160 and the associated *T/V_k●_* per replicate, species and $\theta_{F}$, subsequently averaged arithmetically across the 20 replicates. Relative responses were calculated with respect to the baseline scenario $\theta_{F}=1$. Error bars indicate the 95% confidence interval across replicates. Cases of near-collapse are not shown (> 90% decrease in abundance relative to $\theta_{F}$=1; see Table S3).

Figure S5: Age-at-death (P_T_) and reproductive-disparity (Q_T_) effects underlying the relative response of the variance in lifetime reproductive success (V_k•_) to low and high fishing pressure, by species

The age-at-death effect *P_T_* and the reproductive-disparity effect *Q_T_* were obtained from a Kitagawa decomposition of the change in *V_k•_* relative to the baseline scenario $\theta_{F}=1$ (Materials and Methods, Section 4), averaged arithmetically across cohorts born in years 150 to 160, divided by the mean baseline *V_k•_*, and then averaged arithmetically across the 20 replicates, so that *V_k•_ = P_T_ + Q_T_*. Bars show *P_T_* (green) and *Q_T_* (red), numbers give their values, horizontal lines represent their 95% confidence intervals across replicates, and diamonds depict *V_k•_*. Species are grouped according to the response of *V_k•_* to increasing $\theta_{F}$(↑, ↓ and “constant” denote an increase, a decrease and no trend distinguishable from zero, respectively; Fig. S3). For Atlantic mackerel under low fishing, *P_T_* and Q*_T_* are shown on a logarithmic scale because of their magnitude. †: $\theta_{F}=1.25$ used as the high fishing scenario because of near-collapse at $\theta_{F}=1.5$; ‡: no high fishing scenario because of near-collapse from $\theta_{F}=1.25$ onwards (see Table S3).

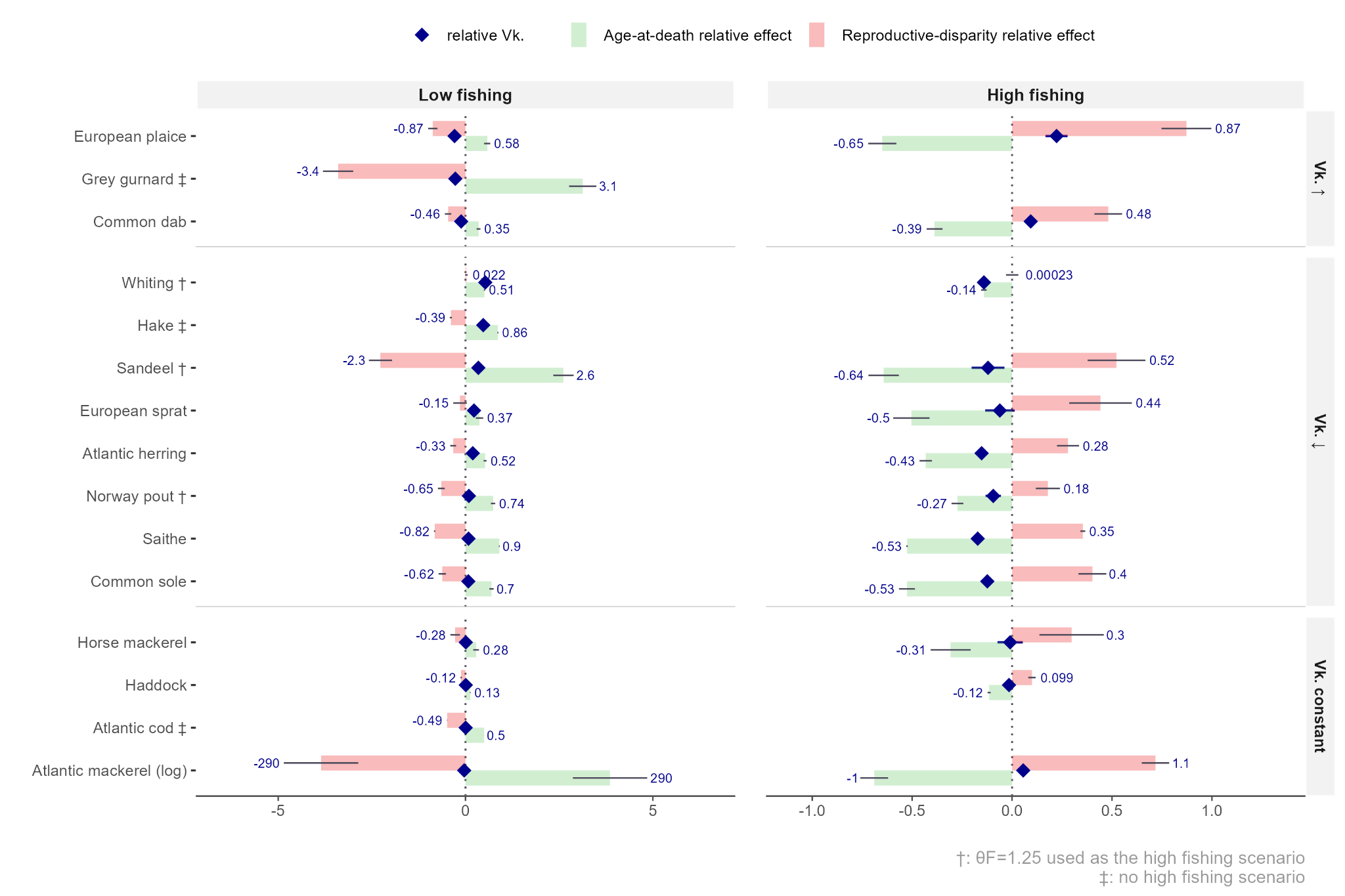

Figure S6: Survival (E_l_) and fecundity (E_b_) effects underlying the relative response of the variance in lifetime reproductive success (V_k•_) to low and high fishing pressure, by species

The survival *E_l_* and the fecundity effect *E_b_* were obtained from a counterfactual decomposition of the change in *V_k•_* relative to the baseline scenario $\theta_{F}=1$ (Materials and Methods, Section 4), averaged arithmetically across cohorts born in years 150 to 160, divided by the mean baseline *V_k•_*, and then averaged arithmetically across the 20 replicates, so that *V_k•_ = E_l_ + E_b_*. Bars show *El* (orange) and *Eb* (blue), numbers give their values, horizontal lines represent their 95% confidence intervals across replicates, and diamonds depict *V_k•_*. Species are grouped according to the response of *V_k_*_•_ to increasing $\theta_{F}$(↑, ↓ and “constant” denote an increase, a decrease and no trend distinguishable from zero, respectively; Fig. S3). For Atlantic mackerel under low fishing, *E_l_* and *E_b_* are shown on a logarithmic scale because of their magnitude. †: $\theta_{F}=1.25$ used as the high fishing scenario because of near-collapse at $\theta_{F}=1.5$; ‡: no high fishing scenario because of near-collapse from $\theta_{F}=1.25$ onwards (see Table S3).

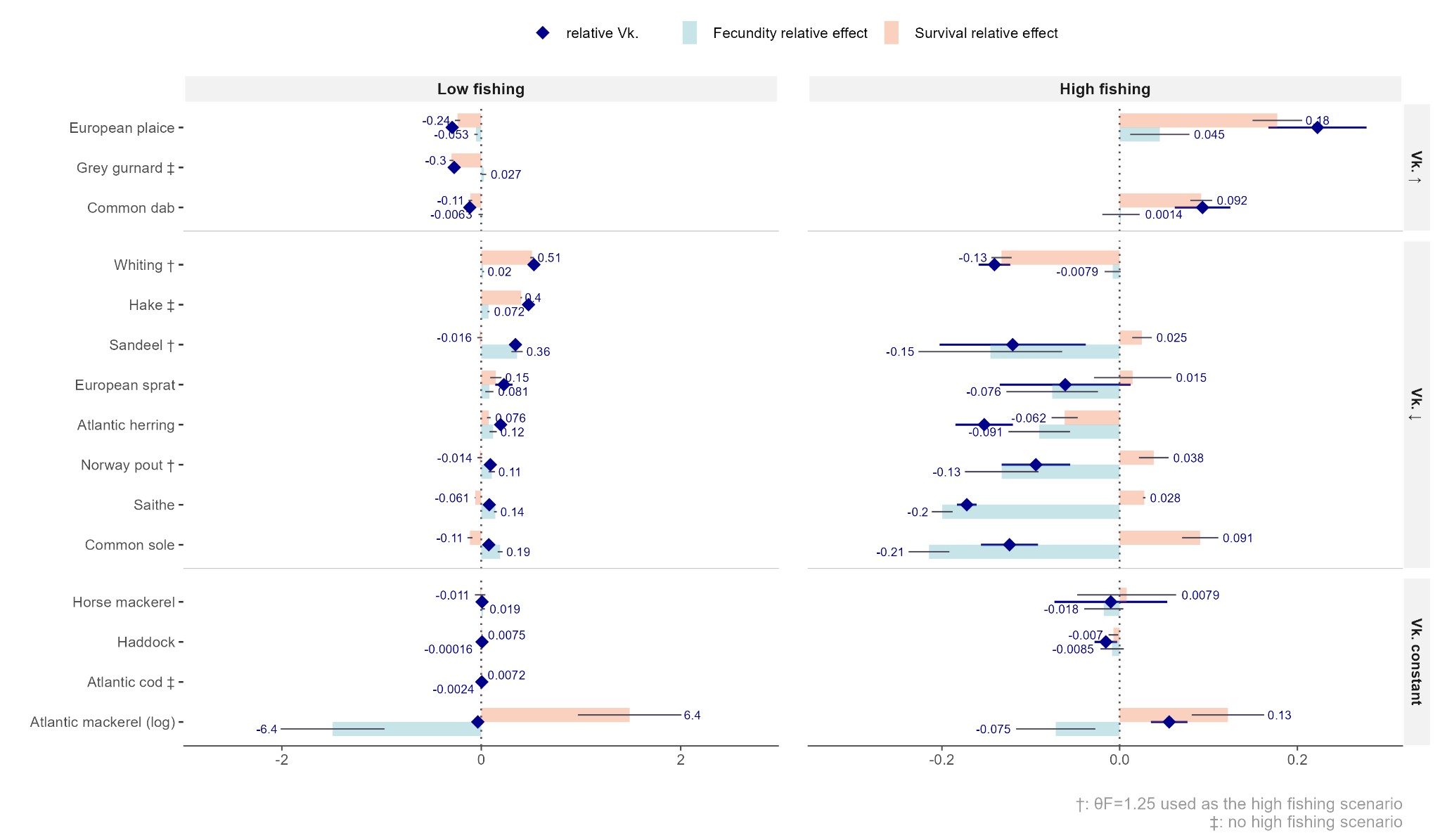

Figure S7: Proportional change of rescaled birth rates b′_x_ with fishing coefficient (θ_F_ ), as a function of age, by species.

Arithmetic mean of ${b'}_{x}$ computed over cohorts born in years 150 to 160 per replicate, species and $\theta_{F}$, subsequently averaged arithmetically across the 20 replicates. Proportional changes were calculated with respect to the baseline scenario $\theta_{F}=1$. Because ${b'}_{x}(\theta_{F})/{b'}_{x}(1) = [b_{x}(\theta_{F})/b_{x}(1)] \times[\Sigma a b_{a}(1)l_{a}(1)/\Sigma a b_{a}(\theta_{F}) l_{a}(\theta_{F})]$, where the second term of the right member of the equation does not depend on age, variation of ${b'}_{x}(\theta_{F})/{b'}_{x}(1)$ with age $x$ reflects changes in the age profile of fecundity only. ${b'}_{x}(\theta_{F})/{b'}_{x}(1)$ decreasing with age indicates that fecundity increased more with $\theta_{F}$ at young than at old ages, flattening the age profile of fecundity (e.g. Atlantic herring). ${b'}_{x}(\theta_{F})/{b'}_{x}(1)$ increasing with age indicates the reverse (e.g. European plaice). Colours and symbols denote the fishing coefficient θ_F_.

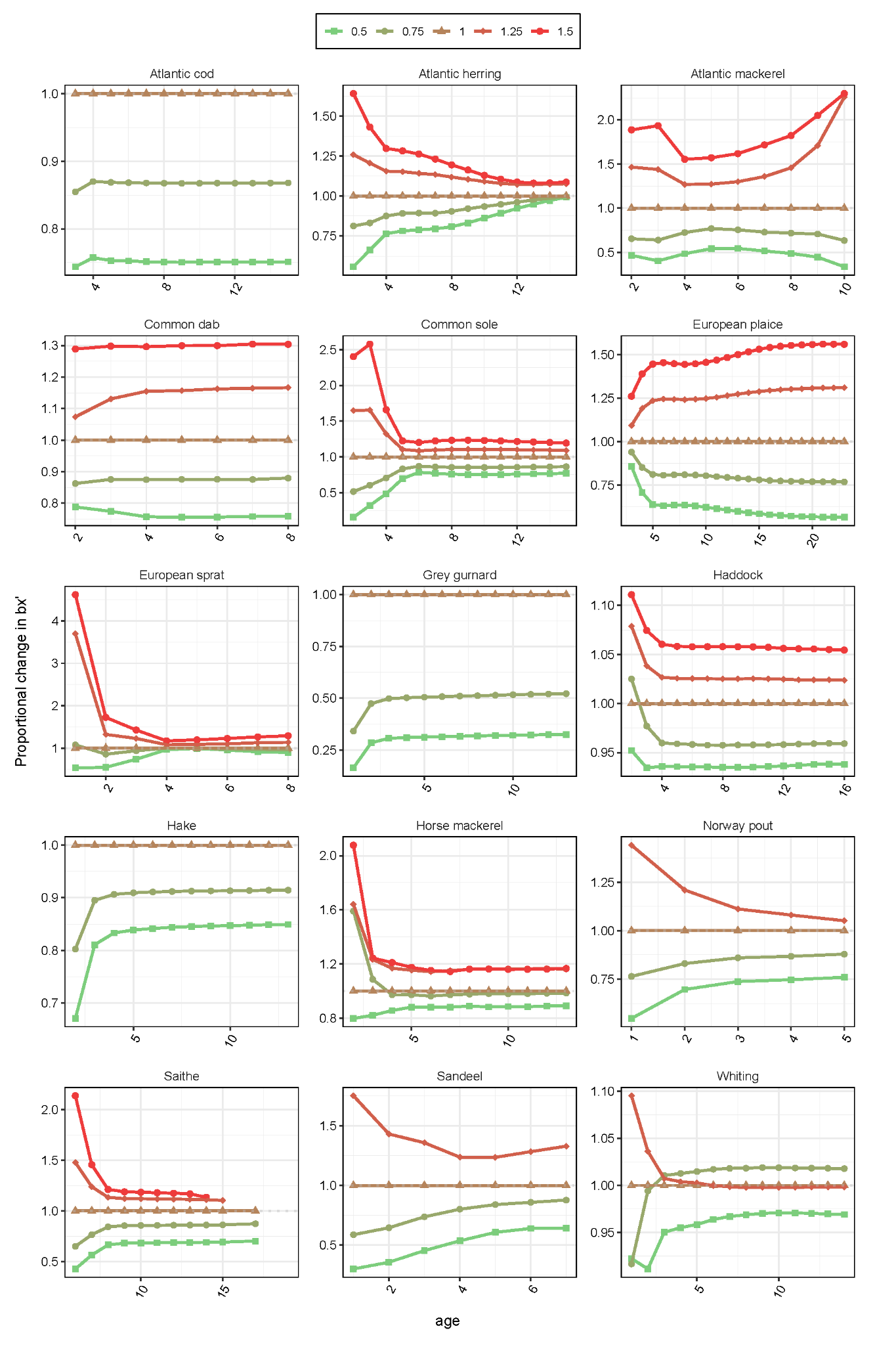

Figure S8: The response of effective (N_e_), census population sizes (N_T_) and their ratio (N_e_/N_T_ ) to fishing coefficient ($\theta_{F}$), against fishing mortality (F), relative to the maximum sustainable yield ($F_{MSY}$), by species.

The relationship between the response of *N_e_*, *N_T_* and *N_e_/N_T_* to fishing mortality and the fishing mortality ($F$) relative to the maximum sustainable yield ($F_{MSY}$). The slopes of the relative response of *N_e_*, *N_T_* and *N_e_/N_T_* were computed over cohorts born in years 150 to 160 per replicate, species and $\theta_{F}$, subsequently averaged arithmetically across the 20 replicates. Relative responses were calculated with respect to the baseline scenario $\theta_{F}=1$. Given $F_{MSY}=c_{MSY}F$, we used ${1/c}_{MSY}$ to estimate $F/F_{MSY}$ at $\theta_{F}$=1 (Cottrant et al., in prep.). Colours correspond to the species; symbols denote the type of response of *N_e_*, *N_T_* or *N_e_/N_T_* to fishing pressure: “Constant” when the slope of the relative responses, weighted by its confidence interval, is below 10% (Table 2), and "Negative" or "Positive" otherwise. The linear model regression curve is represented in grey, with its standard error.

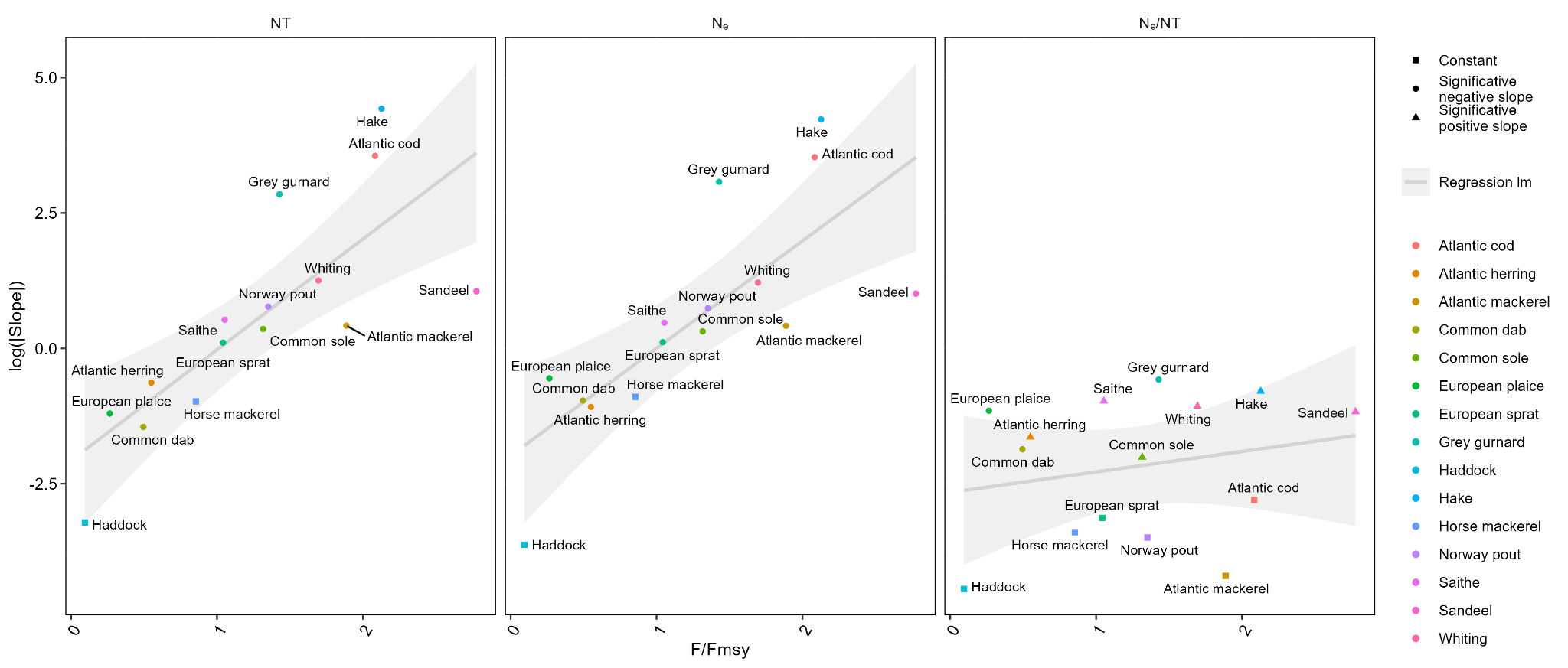
